# 60,000 generations of evolution in perpetual exponential growth

**DOI:** 10.64898/2026.11.28.767365

**Authors:** Antoine Vigouroux, Sadık Yıldız, Andreas Porse, Harrison Steel, Johan Paulsson

## Abstract

We introduce a new long-term evolution experiment in which *Escherichia coli* is selected for maximum growth rate. Using automated dual-chamber turbidostats, we have so far maintained eight populations in permanent exponential phase for 60,000 generations, during which the bacteria evolved to divide in as little as 16.7 minutes. As cells adapt to sustained rapid growth, their latent stationary-phase phenotypes diverge and starvation resistance declines. Despite its simplicity, the experiment displayed surprisingly rich eco-evolutionary dynamics: hypermutators emerge then revert, a prophage in the chromosome gains the ability to invade the population, and DNA replication paradoxically slows down. By selecting for maximum growth rate – a trait that is well-defined, yet emerges from the coordinated activity of the whole organism – we aspire to generate fully interpretable evolutionary trajectories, enabling a more mechanistic understanding of the chain from genotype to phenotype to evolutionary fitness. We make the evolved strains available to the scientific community as new model organisms to study fast growth and its relationship with other traits.

---

Organisms in nature face alternating opportunities and hardships, as resources, physical conditions, and interactions with other organisms keep changing. Even in the Lenski long-term lab evolution experiment [1], where bacteria have been manually transferred to the same fresh medium every day for 38 years, each day brings renewed abundance, rapid growth, resource depletion, and stationary phase [2] (Fig. 1A). Evolution in such responsive mode tends to be rich in complexity, but may also redirect natural selection away from more general tasks of self-replication – or even conflict with these tasks, when mildly deleterious mutations affecting basic traits hitchhike with strongly beneficial context-specific adaptation. Here we set out to run the least eventful evolution experiment possible, by asking what happens when selection is freed from the need to chase each new crisis or opportunity and instead can act, over tens of thousands of generations, to slowly optimize growth and division through the accumulation of small improvements.

**Figure 1.**
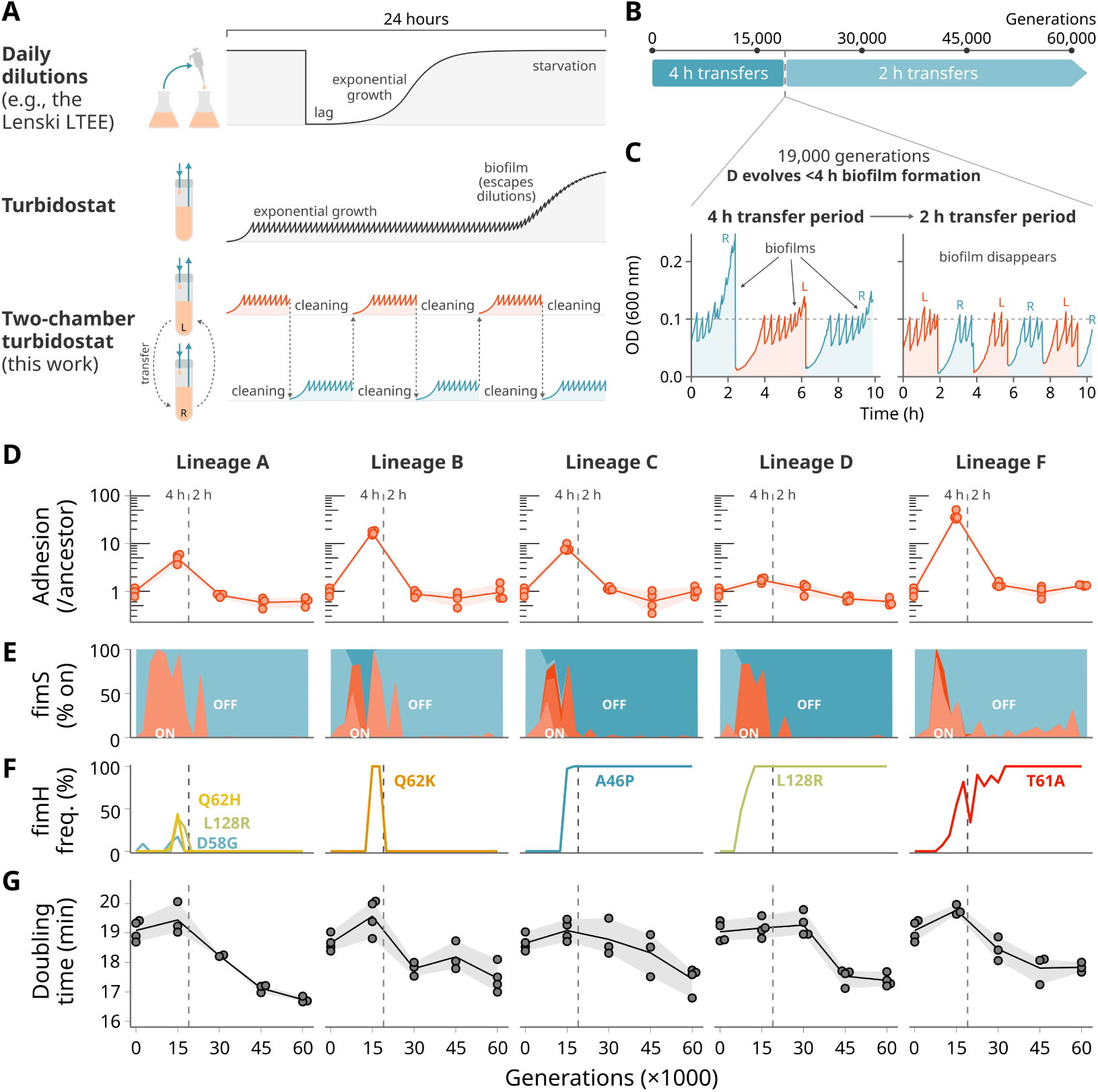
Selective pressures during 60,000 generations in a turbidostat. **A:** The two-chamber turbidostat design keeps cells growing in a constant environment with an excess of nutrients, while preventing escape from dilutions by regularly transferring the cultures to freshly-sterilized reactors. **B:** The experiment ran at a transfer interval of 4 h for 19,000 generations, at which point population D gained the ability to form a biofilm in the reactor in under 4 h. The transfer period was then pushed down to 2 h. **C:** Optical density (OD) in the machine as population D forms a biofilm, around 19,000 generations. After transfer time was reduced to 2h, the biofilms disappeared. **D:** Cell adhesion measured by crystal violet assays after ≈3.5h of growth, normalized to the ancestor. **E:** Fraction of *fimS* in the ON (red) and OFF (blue) orientations, estimated from whole-genome sequencing reads. Darker shades of red and blue represent mutations near the *fimS* inverted repeats. **F:** Frequency of mutant alleles in the FimH adhesin over time. **G:** Doubling times throughout the experiment, with points representing independent replicates. The vertical dashed line shows the time at which transfer interval was reduced.

Eliminating all major situation-specific opportunities for selection is technically challenging. We used *Escherichia coli*, a model organism where growth has been well characterized and we can choose close-to-optimal temperature, nutrients, and osmolarity to ensure rare mortality and growth rates close to the upper limits. We then kept that close-to-optimal environment near-constant by maintaining a low cell density through automated fluid renewals, keeping populations below the threshold where cells begin to compete for resources [3], while also ensuring frequent enough dilutions to avoid severe population bottlenecks. Finally, because the low selective pressure we aim to achieve requires the accumulation of many small-effect mutations for any noticeable phenotypic shift, and because each such mutation will be slow to fix, the experiment would have to run for tens of thousands of generations.

To this end, we first sought to build a highly precise turbidostat, sensitive enough to maintain bacteria at low density, and robust enough to operate on long-term evolutionary timescales. However, evolution experiments in turbidostats also exert strong selective pressure on cells to evade dilution, rewarding cells that adhere to the vessel walls or otherwise avoid the outflow tract [4] (Fig. 1A). We solved this by employing a new version of automated dual-chamber systems [5]. In this design, one of the periodic dilution steps involves transferring the culture into a separate, clean chamber. While adhering cells are favored at every dilution within a single chamber, they are heavily penalized during chamber-to-chamber transfers. To maximize this penalty, we initially transferred about one tenth of the culture to the other reactor every 4 hours. This was made possible by extensive optimization for automated dilution, transfer, sterilization and everything from bleaching discarded cells to automatically mixing the growth medium (Extended Data Fig. 1, Supplementary Note 1). Our apparatus allows *E. coli* to complete about 80 generations per day in a constant, homogeneous rich medium, almost indefinitely, with minimal human intervention. This paper describes the first 60,000 generations of this ongoing experiment, arguably corresponding to about a century of evolution in natural populations [6].

## Results

### Long-term adaptation in a dual-chamber turbidostat

Our system consists of a network of turbidostats, where 10 ml cultures are maintained at optical densities (OD) between 0.01 and 0.1 at all times with agitation, to prevent oxygen limitation, significant pH changes or starvation [3]. In this setup, our original wild-type *E. coli* grows with a stable doubling time of ≈19 min.

While cells grow in one chamber, the other is sterilized with bleach and thoroughly rinsed with sterile water, leaving no place for cells to escape cleaning (Extended Data Fig. 1B). Every three days, we collect samples and store them at −80°C, forming a “fossil record” of the evolutionary trajectories. Every 2,500 generations, we sequence the metagenome of every population.

Our apparatus maintains 8 populations in parallel. However, a close examination of sequencing data at 35,000 generations revealed that cells from one population had invaded and displaced three others during the first half of the experiment. To prevent further cross-contamination, we modified the set-up and also added unique barcodes inserted in the chromosomes of each lineage, allowing quick identification by PCR (methods). No cross-contaminations have been observed since. For phenotypic characterization, we focus on the five populations that were never replaced (A, B, C, D and F), treating the remaining three as partial replays of the experiment.

Initially, cells were transferred to a new reactor every 4 hours, based on the expectation that biofilm formation would require longer residence times, and that cells that escape dilutions by sticking to the vessel would then fail to be transferred [7, 8]. However, roughly 19,000 generations in, cells from population D acquired the ability to build measurable biofilms within 2-3 h of arriving to a new tube (Fig. 1BC). Further tests showed that faster adhesion had emerged in all lineages, up to 39±5-fold in a crystal violet assay (all p<0.004, two-sided Welch with Benjamini-Hochberg correction, Fig. 1D). Sequence analysis in turn revealed that the Fim switch (*fimS*) – an invertible regulator of adhesion through fimbriae production [9] – had turned predominantly to the “on” orientation (Fig. 1E, methods). We further observed new mutations in the inverted repeats (IR) of *fimS*, possibly altering the switching frequency (Fig. 1E, dark red/blue). In addition, the fimbriae themselves were heavily mutated: the pilus tip adhesin FimH [10], despite its small footprint (903 bp), received 9 mutations, including parallel mutations in the same residue (Fig. 1F), one of which (V77A) was already reported in a short-term evolution experiment selecting for non-specific adhesion [11]. This coincided with a decline in all lineages’ growth rate (one-sided binomial test, p = 0.031, Fig. 1G), measured in the planktonic state in separate OD readers (Extended Data Fig. 2, methods).

To understand how the change in transfer time re-balanced the selective pressures for biofilm formation and growth, we developed a quantitative model of the experiment (Supplementary Note 2). Consider a mutant that spends a small fraction *ε* of its time in an attached state, during which its growth rate is reduced by Δ*μ_a_* below the basal detached rate *μ*, and whose adhesion machinery reduces its growth rate by Δ*μ_c_* in both states. Assuming attachment and detachment equilibrate rapidly, the mutant’s logarithmic selection coefficient over a cycle duration Θ with *n* dilutions is approximately *s* ≈ *ε* (*n*− 1−Δ*μ_a_*Θ) −Δ*μ_c_*Θ: each dilution contributes a benefit, each transfer a penalty, and slower growth a cost that accumulates throughout the cycle. With a 4-hour interval (*n* ≈ 9), the full model predicts that dilution protection can offset substantial costs paid in both states: without any adhesion cost, attachment remains favored unless attached cells divide more than three times slower than planktonic cells (Δ*μ_a_*/*μ* ≳ 0.7). However, our model shows that a short enough transfer interval can remove most of these protective opportunities. For example, if we assume the observed ∼5% slowing of planktonic growth at the peak of adhesion reflects the cost of the adhesion machinery, this same cost makes adhesion uncompetitive at 2 h per transfer if attached growth incurs any additional penalty greater than ∼12% of the reference planktonic growth rate, *μ*. Shorter cycles therefore favor both loss of costly adhesion, *and* selection for faster planktonic growth.

We thus optimized the machine further to bring the transfer interval down to 2 hours. This caused the biofilms to quickly vanish (Fig. 1C) and we could pursue the experiment for 40,000 generations and counting, with no sign of reactor adhesion so far. During this second stage of the experiment, the growth rates of all lineages increased sharply, eventually exceeding that of the ancestor (Dunnett’s test, all p<0.01, Fig. 1G). By 60,000 generations, the fastest strain achieves a generation time of 16.73±0.10 min (Extended Data Fig. 2A) – exceeding the ancestor’s growth rate by 14%, and among the fastest ever recorded for *E. coli*. Concurrently, the propensity for adhesion declined (Fig. 1D), the vast majority of *fimS* switched to the “off” orientation (Fig. 1E), and many of the *fimH* mutations present before 19,000 generations disappeared or reverted (Fig. 1F). Curiously, a small fraction of the *fimH* variants from this era never reverted – as *fimS* predominantly switched to the “off” position, fimbrial proteins ceased to be expressed, making the *fimH* mutations phenotypically invisible. This suggests that the cells are preserving a memory of previous adaptations through the *fim* switch – the *fimH* mutants are still present in the chromosome 40,000 generations later, and could potentially be reactivated should conditions become appropriate again.

### Convergence and contingency in genome evolution

A common observation in ALE is the emergence of hypermutators [13–16]. The present experiment is no exception, with 3 lineages acquiring mutations in the mismatch-repair system (Fig. 2AB): a G696E missense SNP in *mutS*, a 6-bp deletion in *mutL* and a point mutation in the pMutS promoter, causing a 40±7, 8.5±2 and 4.4±0.4-fold increase in mutation rate respectively (Fig. 2B, Extended Data Fig. 3AB). Per generation, mutations accumulate slower than in the LTEE (gray lines in fig. 2B). However, 60,000 generations in the Lenski experiment amounts to 25 years of evolution, compared to 2 years in the present setup – making the mutation fixation rate per unit time an order of magnitude higher in our conditions. Furthermore, while the Lenski lines accumulated hundreds of large insertions and deletions [17], these were extremely rare in our setup, with a grand total of eleven deletions >30 bp reaching fixation by 60,000 generations, three of which being the same 11-kb deletion from cryptic prophage CP4-6 (Extended Data Fig. 9A). This pattern suggests that DNA replication errors dominate the present experiment, while replication-independent mutations (DNA damage, mobile element insertions) play a much larger role in the daily-dilution design. Cross-contaminations make the *mutS*(G696E) variant particularly interesting: shortly after it occurred in population F, this population took over 3 other lineages, making it possible to observe its fate 4 times in parallel. Strikingly, *mutS*(G696E) eventually reverted to the wild-type allele in every single branch, bringing the mutation rate back to the original level (Fig. 2AB). We further discuss the possible causes for the emergence of mutators in Supplementary Note 4.

**Figure 2.**
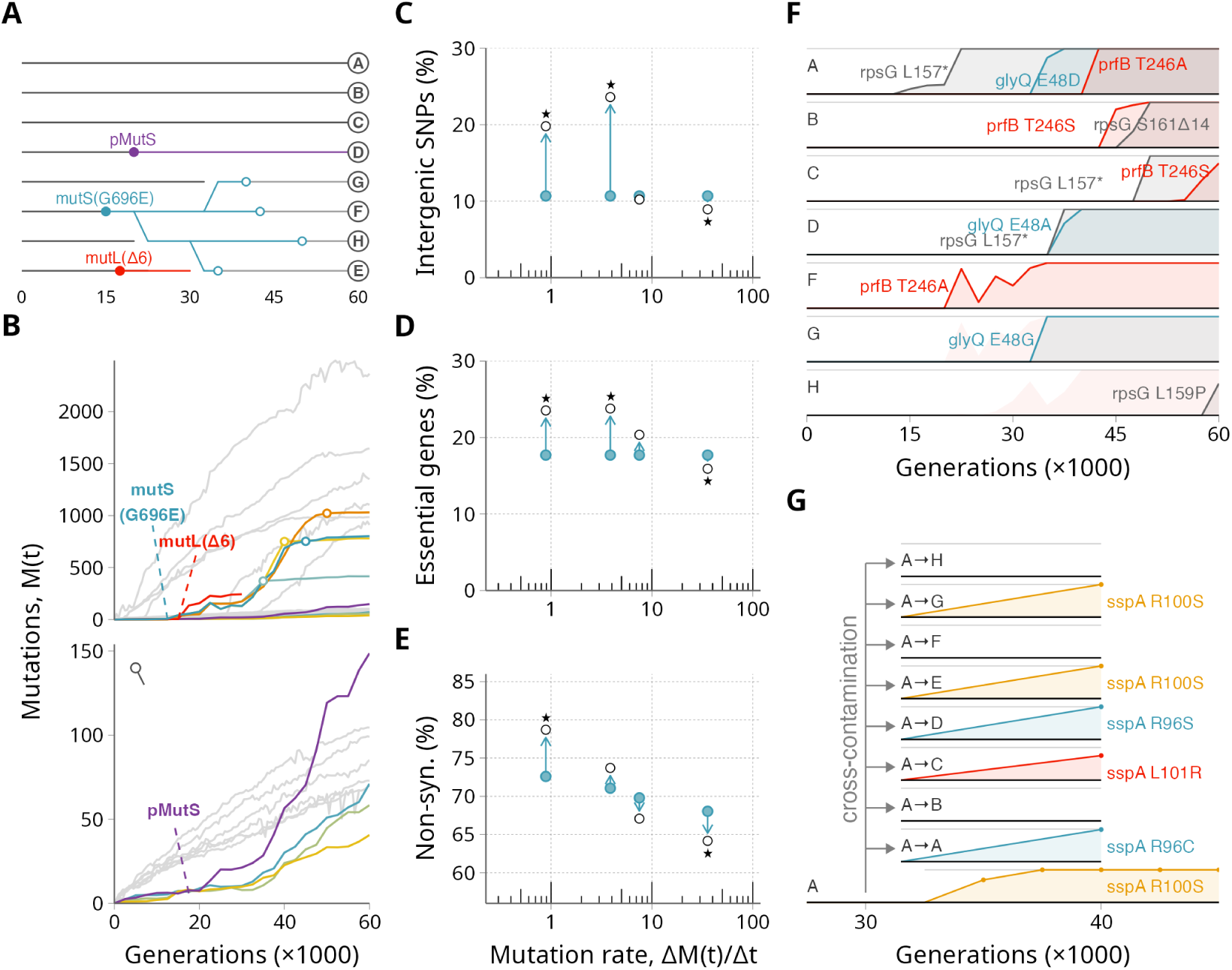
Mutation dynamics and evolutionary convergence across lineages. **A:** Overview of the 8 populations, including cross-contaminations, the emergence of mutator alleles (solid circles) and their reversions (hollow circles). **B:** Accumulation of mutations throughout the experiment. *M*(*t*) is the sum of allele frequencies for all detected variants. The gray lines represent the Lenski LTEE for comparison (data from Good et al. [12]). Bottom panel: zoom on lineages with a lower mutation rate. **CDE:** Enrichment of different types of mutation as a function of mutation rate for each of the 4 mutation rate backgrounds. Blue circles show the expected fraction under a neutral model; hollow circles show the observed fraction. Stars show significance of a two-sided binomial test at the 5% threshold after Holm-Bonferroni correction. **F:** Frequencies of recurring mutations at three specific loci, corresponding to positions where MG1655-based strains carry a highly-unusual allele. Red shaded areas in F represent the presence of *prfB*(T246A) from cross-contaminations. **G:** Parallel occurrence of adjacent *sspA* mutations in the offspring of population A, when it temporarily invaded all reactors (top) and in the main A lineage after resumption (bottom).

Hypermutators provide a window into the forces that constrain mutation accumulation. While, in all cases, the mutated regions deviate from neutrality (Extended Data Fig. 4), the patterns of mutation accumulation are distinct between non-mutators and hypermutators – and in some aspects, opposite (Fig. 2CDE). At low mutation rates, mutations are more likely to affect intergenic regions (Fig. 2C), especially promoters (Extended Data Fig. 5), essential genes (Fig. 2D), and to be non-synonymous (Fig. 2E). At the highest mutation rates (in *mutS*G696E), the pattern is mirrored: non-synonymous, intergenic and essential-gene mutations are *less* frequent than expected by chance. This can be explained by different degrees of genetic hitchhiking: at a low mutation rate, hitchhiking is low and mutations rise in frequency owing to a direct fitness benefit. In hypermutators, however, most mutations are hitchhikers – and since deleterious hitchhikers are purged by purifying selection, only the ones without a large fitness effect are detected, resulting in a depletion in the most impactful categories of mutations (non-synonymous, intergenic, and in essential genes).

#### Evolution fixes the scars of MG1655’s domestication

A precise breakdown of which pathways are the most affected is left to future work; here we focus on a few striking cases of parallel evolution.

Three loci in particular emerged as mutational hotspots (Fig. 2F). The first is the C-terminus of the S7 ribosomal subunit *rpsG*: three lineages fixed a L157* nonsense mutation truncating the protein by 23 residues, one fixed a 14-bp deletion in the same area, and a recent L159P substitution appears on its way to fixation in a fifth lineage. The second one is Thr^246^ in the release factor RF2 (*prfB*), mutated four times independently. The third is Glu^48^ in the glycine-tRNA ligase subunit *glyQ*, with three fixed mutations. Analysing a database of 2,623 diverse wild-type strains [18], we found that these mutations target positions where MG1655 (the parent strain of our ancestor) is highly unusual due to mutations acquired during early laboratory passage. In fact, the *rpsG* [19] and prfB [20] alleles were both reported to cause specific defects in MG1655. We are unaware of prior work on the Glu^48^ allele of *glyQ*, but its rarity in wild strains (0.2%) and its frequent mutation here suggest important unknown effects on MG1655’s physiology. Interestingly, our mutants did not always revert to the consensus allele – for instance, 99.8% of wild strains carry Ala^48^ in *glyQ*, but two of our three mutants acquired a novel allele (Asp, Gly) rather than reverting. Retrospectively, we found similar mutations in a previous ALE of MG1655 in glucose minimal medium [16], but there each appeared only once, and thus went unnoticed. This indicates that correcting the scars of lab domestication is one of the most effective paths to faster growth, a reminder that MG1655-derived strains may not be adequate models of natural *E. coli* [21].

#### Evidence of contingency in temporary cross-contaminations

A second striking case of convergence arose during a temporary cross-contamination event around 32,000 generations, when a reactor overflow caused population A to invade all other reactors – an event we only detected 10,000 generations later. To exploit this as an opportunity to study evolutionary contingency, we sequenced the 8 parallel branches. Intriguingly, 5 out of 8 replays carried mutations in a 17-bp region in the stringent starvation protein *sspA* (R96C, R96S, 2×R100S and L101R, Fig. 2G). This region is conserved and structurally-important [22], suggesting a specific gain of function. As we resumed the experiment from a checkpoint predating contamination, we anticipated that a similar *sspA* mutation would arise again in the newly-restarted population A. Indeed, a R100S mutation in A was detected 2,500 generations later, and fixed shortly after (Fig. 2G, bottom). As the other seven lineages remain free of any mutation around these residues 28,000 generations later, this was likely potentiated by a recent change in the genome. The most plausible candidate is *gcvR*(D104N), first detected in A at 30,000 generations, preceded by three mutations (*napA*(R567P), *purL*(L206R), and an intergenic SNP upstream of *flhD*) arising at 20,000 generations. SspA is a non-essential protein of elusive function believed to inhibit transcription activity of *E. coli σ*70-RNAP [23], with downstream involvement in peptidoglycan synthesis [24], acid resistance [22], P1-phage induction [25] and CRISPR adaptation [26]. A change of function in this gene may upregulate transcription from *σ*70 promoters (and down-regulate expression from stress-related *σ*S), though why this is potentiated by previous mutations in *one* lineage of our experiment is our contribution to the mystery surrounding this gene.

### Divergence and degradation of latent traits

Selecting for well-defined traits can also teach us about the traits that were *not* under selection. The most prominent candidate for a trade-off with growth is motility: flagella consume roughly 10% of the cell’s energy budget [27] and confer no obvious advantage in our well-mixed reactors. Accordingly, motility declined sharply in all lineages by 15,000 generations and disappeared entirely by 30,000 (Fig. 3A, Extended Data fig. 6).

**Figure 3.**
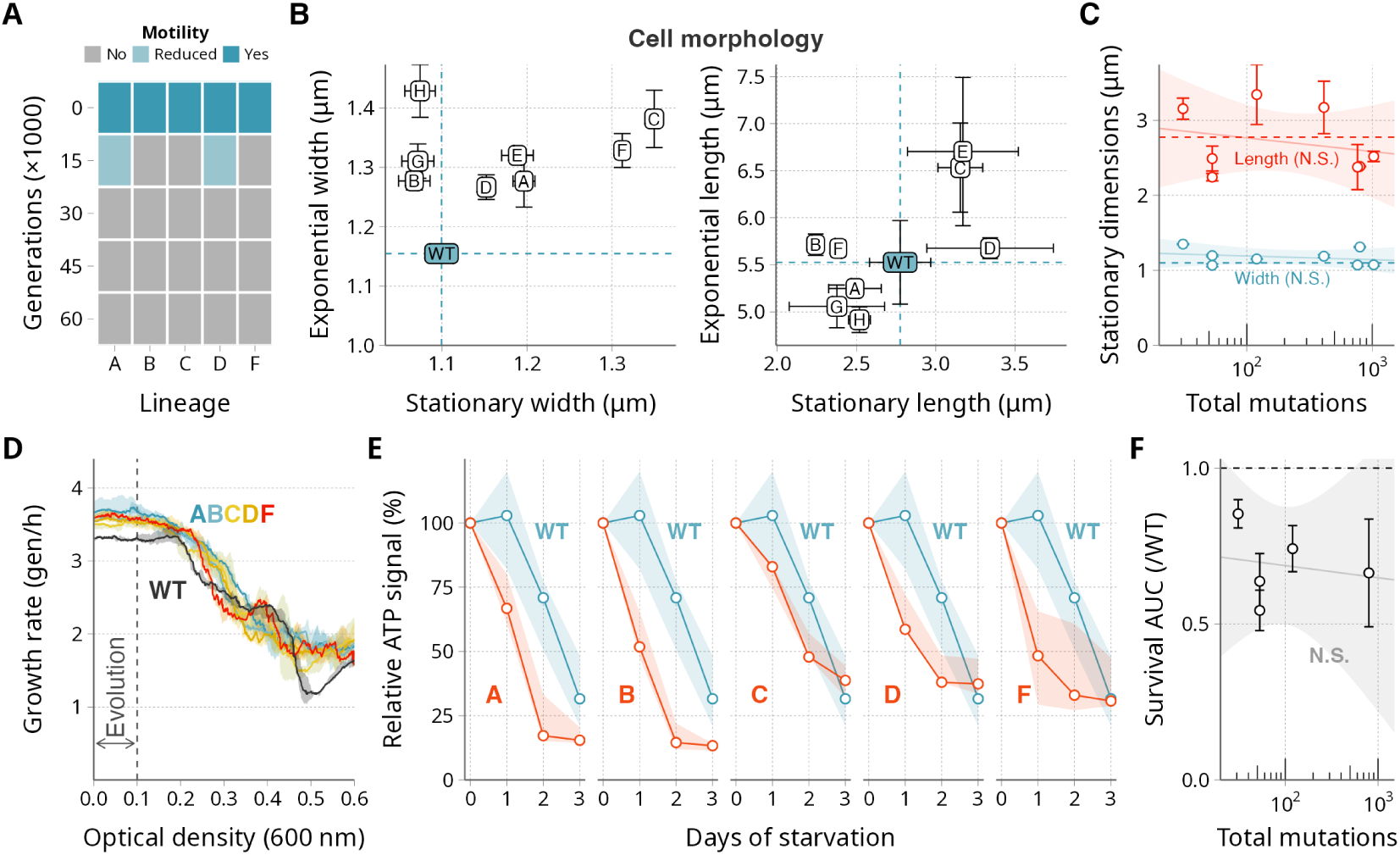
Phenotypic changes in latent traits. **A:** Loss of cell motility over the course of evolution. “Reduced” means that most cells are immobile, but a few motile cells are still observed in a microscopy assay. **B:** Average cell width and length for the 60,000-generation populations, compared to the ancestor (blue). **C:** Comparison of stationary morphology to the total number of fixed mutations. **D:** Apparent growth rate as a function of optical density, throughout the growth curve, for WT (black) and evolved (color) populations. Lines: median of 3-4 biological replicates. Shaded area: minimum and maximum. Separate plots are available in Extended Data Fig. 7. **E:** Relative cell viability (BacTiter Glo ATP signal) over days of starvation, compared to viability at the onset of stationary phase. Points and shaded areas show the minimum, median and maximum of three replicates. **F:** Comparison of the area under curve (AUC) of relative viability to the number of fixed mutations in each lineage. N.S.: not significant. WT: wild-type. Points with error bars show the mean±standard deviation of 3 biological replicates.

A more intriguing case is the fate of stationary-phase traits. As wild *E. coli* constantly cycles between periods of feast and famine [28, 29], it has evolved an extensive regulatory toolkit for shifting into a distinct starvation-survival state [30]. Here, the cells have not experienced this state in 60,000 generations, giving a rare opportunity to examine the evolution of a latent, unrealized phenotype [31, 32]. As an easily-accessible phenotype, we measure cell morphology in both exponential and stationary phase. Like in the Lenski LTEE analyses of Grant et al. [33], we observe a large increase in volume for exponentially-growing cells (+15 to +70%, Fig. 3B), owing to higher cell diameters. In the LTEE, this increase is also seen in stationary cells, with a strong correlation between the two [33]. By contrast, in our lineages stationary-phase diameters diverged in seemingly random directions (Fig. 3B). Even lineages with shared ancestry from cross-contaminations (G and F; E and H) often changed in opposite ways. We find no correlation between exponential and stationary diameter (Fig. 3B), suggesting an alteration of the mechanisms that govern the transition [34–36]. There was no significant link between the changes and the number of accumulated mutations (regression slope t-test, DF=6, p=0.50 for width; p=0.54 for length; Fig. 3C), in line with previous findings that mutation supply is not the main driver of latent trait evolution [37].

To learn more about the transition out of exponential growth, we estimated the apparent growth rate of ancestral and evolved cells throughout the growth curve (Fig. 3D, Extended Data Fig. 2 and 7). As a coarse overview of growth dynamics, it reveals a common pattern among evolved lineages: while the ancestor exhibits two sharp bumps at OD 0.2 and 0.45 (presumably corresponding to diauxic shifts), most evolved lineages slow down gradually over that range. Further research is needed to dissect the origins of these changes and the regulatory rewiring underlying adaptation to the turbidostat environment.

To assess whether fast exponential growth came at the expense of starvation survival, we tracked the viability of evolved populations over three days, using a luminescence-based assay (methods). While the ancestor retained nearly full viability after 24 hours, evolved lineages declined by 17-52% (Fig. 3E). Meanwhile, the ancestor’s viability only decayed after a one-day delay. Here again, the loss of viability was not significantly different in lineages with more mutations (regression slope t-test, DF=3, p=0.77; Fig. 3F), suggesting active trade-offs with exponential-phase mechanisms, rather than the passive accumulation of mutations in stationary-phase circuits.

### Spontaneous mutations in a prophage trigger catastrophic lysis events

The most mutated gene in the entire experiment was the ferrichrome transporter *fhuA* (Fig. 4A). These mutations were highly destructive, with 1 multi-residue deletions, 4 mobile element insertions, 7 frameshifts and 2 premature stop codons. Curiously, they occurred in bursts, at different times in different populations. By 60,000 generations, every population but one fixed exactly one *fhuA* variant, and the last lineage appears on its way to fixing one too (Fig. 4A). While its role as a ferrichrome transporter is unlikely to matter in the current setting, *fhuA* is also the entry point of several bacteriophages [38]. Suspecting phage contamination, we searched for phage genomes in the sequencing data and eventually detected reads mapping to Φ80 [39]. Closer inspection revealed that the prophage was not an external contaminant, but had been present since the very beginning (Fig. 4B), stealthily integrated in the ancestor’s chromosome [40, 41]. In our conditions, the ancestor produces Φ80 virions continuously at a low rate, yielding up to 20 PFU/μl at OD 0.1 (Fig. 4C). These virions cannot super-infect cells that already carry the prophage (Fig. 4E, left), but their constant production inflicts a burden on the cells. Consequently, several lineages lost the prophage over the course of evolution (Fig. 4B, Extended Data Fig. 8A), or otherwise silenced its production (Fig. 4C).

**Figure 4.**
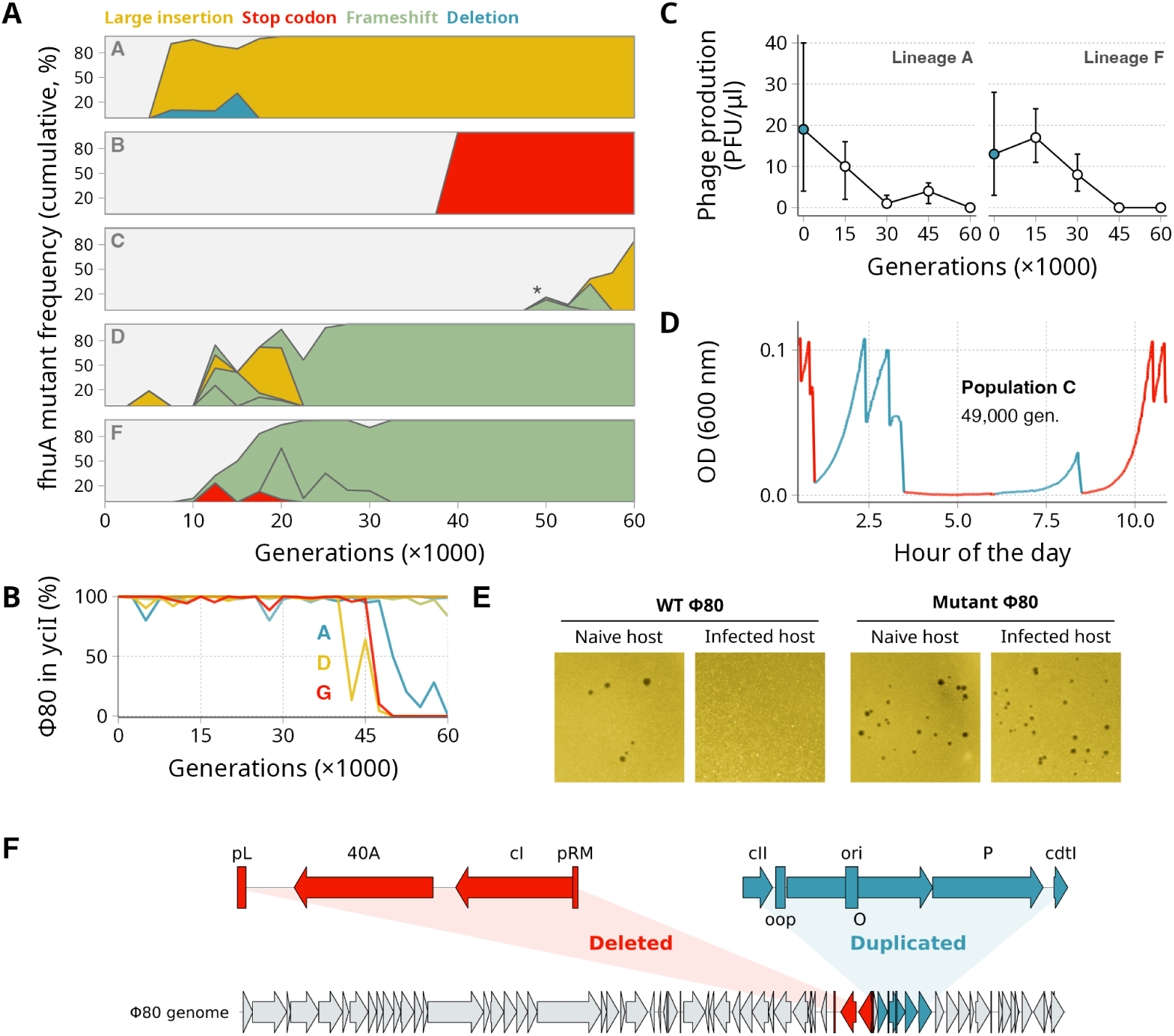
Long-term dynamics of a stealth prophage and its infectious mutant. **A:** Cumulative frequencies of mutations in *fhuA*. Different colors indicate different types of mutations – large insertions, deletions, nonsense SNPs and frameshifts. The star refers to the event plotted in panel D. **B:** Frequency of Φ80 insertion in its primary site (near *yciI*) in the sequencing data. **C:** Number of plaque-forming units (PFU) per microliter in a culture at 0.1 OD, for populations A and F, at different points during evolution. Error bars: minimum, mean and maximum of 3 independent replicates. **D:** Optical density curves from the machine corresponding to a putative lysogenic-to-lytic conversion event in population C (49,000 gen.). The two colors represent the two alternating reactors. **E:** Plaque assay showing the ability of the mutant Φ80 isolated from population D at 12,500 generations to lyse a lawn of naive (MG1655) or infected (VH1000) hosts, compared to wild-type Φ80. **F:** Genome map of the mutant Φ80 phage isolated from D. Point mutations are not shown.

Crucially, because Φ80 cannot super-infect lysogens, its presence alone does not explain the emergence of *fhuA* mutations. We hypothesized instead that, given sufficient time, the prophage would randomly acquire mutations rendering it insensitive to lysogenic control. Such a mutant would then lyse the population, subsequently selecting for *fhuA* mutants. Such a population collapse should be visible in the machine’s optical density traces. Indeed, we identified a likely candidate for population C at 49,000 generations (Figure 4D). The dynamics are broadly compatible with the selection of *fhuA* mutants and the elimination of the mutant phage by dilution.

We then sought to isolate the mutant phages from the frozen fossil record. A sample from population D at 12,500 generations produced numerous plaques on sensitive lawns, and we confirmed that this isolate could infect and lyse Φ80 lysogens (Fig. 4E, right). Sequencing its genome revealed that a recombination between the pL and pRM promoters eliminated the cI repressor – the main regulator of lysogeny – and 40A, a protein thought to impede superinfection [39]. The deletion removes the oR2 and oR3 operators while leaving the pR promoter’s −35/-10 boxes intact, likely causing constitutive expression of the early lytic genes (Fig. 4F). Our isolated lytic phage carries additional mutations that are never observed in the prophage form, including a duplication of its origin of replication and a S61R mutation in the gp22-like protein, presumed to be responsible for *fhuA* specificity [39]. While the conversion to lytic kills most of the population (Fig. 4D), the *fhuA* mutations often took several thousand generations to fix. One possibility is that, immediately after lysis, the resistant population contains hundreds of different new *fhuA* mutants, each of them too rare to be detected in metagenomic sequencing. Later, as evolution selects for unrelated beneficial mutants, the *fhuA* mutations then rise by genetic hitch-hiking, generating the wave pattern we observe (Fig. 4A). However, re-infecting samples of population C after the first lytic phage eruption reveals that they are still partially sensitive (Extended Data Fig. 8B). While a more extensive investigation of our high-resolution samples will be required to fully understand the co-evolutionary dynamics, this demonstrates that rare, specific mutations may cause a thriving population of bacteria to spontaneously self-destruct. This goes against the common theoretical assumption that highly-deleterious mutations are simply purged with no major impact on the global dynamics – here, they left permanent marks in the bacteria’s genomes.

### Paradoxical slow-down of DNA replication

As cells were selected for maximisation of growth, they accumulated mutations in essential central-dogma pathways such as DNA replication. Some were observed multiple times in independent lineages, such as *nrdA*(C278G) (the rate-limiting enzyme for dNTP production [42, 43]), or *dnaE*(V786A) (the core subunit of the DNA polymerase [44]), pointing to specific gains of function. But the effect of DNA replication speed on growth rate is not *a priori* obvious, owing to *E. coli*’s ability to initiate new rounds of replication before the previous one terminates [45, 46] (Fig. 5A).

**Figure 5.**
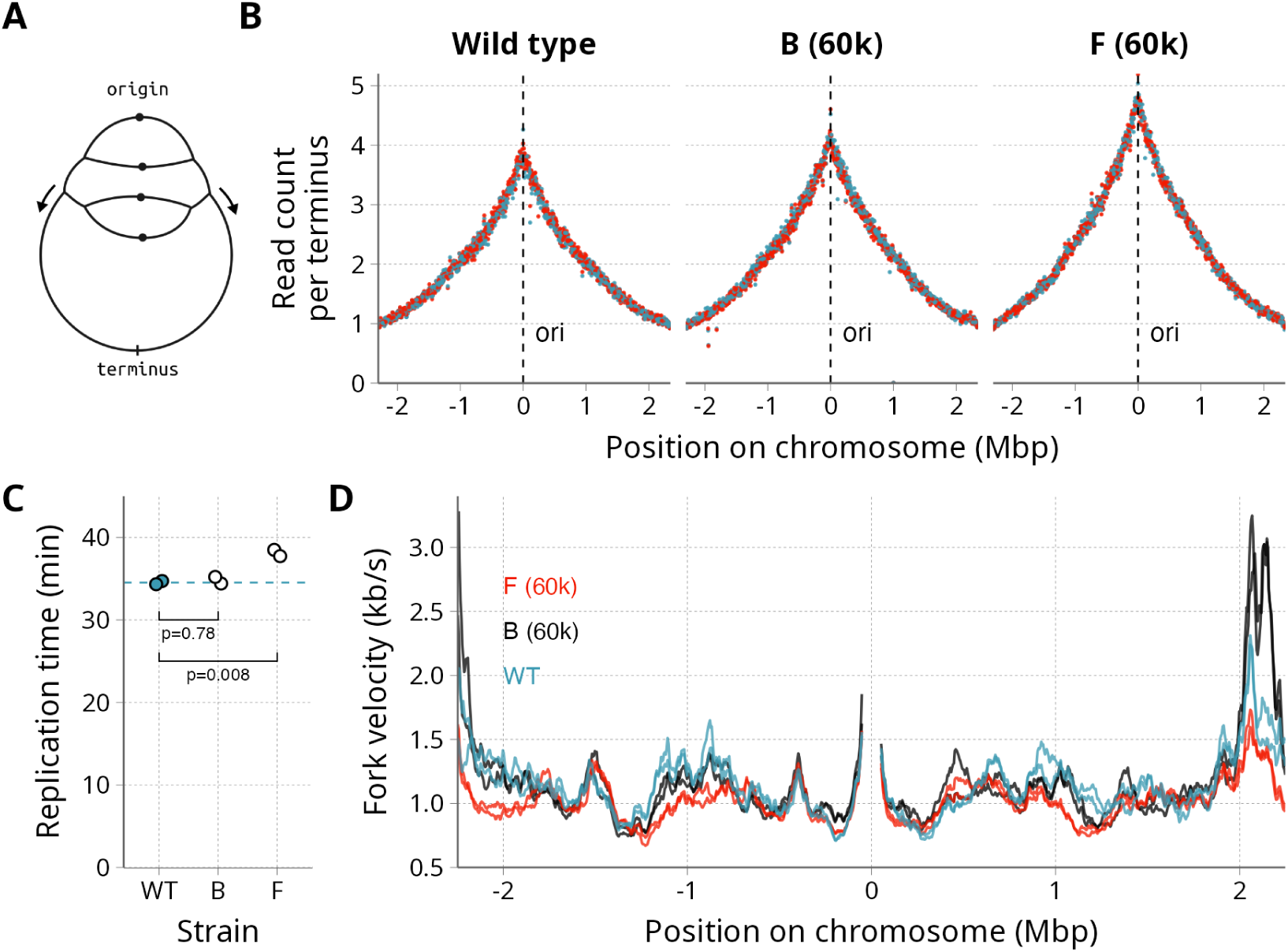
Slow-down of replication forks in population F. **A:** Sketch of multi-fork replication, showing four origins and six replication forks. **B:** Mean coverage per position of 5000-bp sections of the chromosome for the ancestor, B and F after 60,000 generations of evolution, scaled to the number of termini. The two colors represent two independent replicates. Ori: origin of replication. **C:** Total chromosome replication time, inferred from read counts and growth rates measured at harvest time for the same sample. **D:** Instantaneous velocity of the replication fork along the chromosome. The two lines of the same color represent the two replicates.

We inferred the dynamics of chromosome replication by bulk sequencing, as read counts reflect the relative copy number of each locus [47]. Based on preliminary analyses, we re-sequenced populations B, F, and the ancestor in exponential phase, while simultaneously recording growth rate. Both evolved populations show an elevated origin/terminus ratio (3.94±0.03 for B and 4.57±0.01 for F, compared to 3.71±0.04 for WT, Fig. 5B). In the case of B, the change is plainly explained by faster growth – accounting for it, replication speed remained the same. For F, however, the increase is higher than expected from growth rate only – while chromosome replication takes 34.5±0.3 min in the ancestor, it rose to 38.1±0.5 min in F, a 10% increase (two-sided Dunnett’s test, p=0.008, Fig. 5C). In other words, while population F grows significantly faster than the ancestor, it is replicating its chromosome *slower*. The velocity of replication forks along the chromosome, estimated with the same method, shows that the slow-down is concentrated on some regions, and unchanged in others (Fig. 5D). It is unclear whether this drop was actively selected for. For example, as genes critical for fast growth (especially rRNA) tend to cluster near the origin [48, 49], slowing down replication could amplify the imbalance between origin-side and terminus-side regions, offering a simple way to globally reallocate gene expression in favor of rapid growth [50]. Another possibility is that slow replication reduces mutation rate, alleviating the load from the *mutS*(G696E) hyper-mutator allele [51–53]. Combined with the fact that, unlike previous experiments [17, 54, 55], we observe no large reduction in genome size, this demonstrates that DNA replication is not a bottleneck for fast growth, even at doubling times way below that of the ancestor. Integrating these findings within broader theories of prokaryotic bioenergetics [56–60] and genome streamlining [61, 62] represents an exciting avenue for future work.

## Discussion

When we designed this long-term evolution experiment in a simple and uniform environment, we expected slow and gradual optimization of metabolic processes over many years. Instead, the first 60,000 generations proved remarkably eventful. Many unanticipated phenomena emerged, highlighting the potential of this experiment for illuminating new dimensions of *E. coli* biology and evolutionary biology more broadly. The emergence of biofilms within a 4-hour window illustrates the difficulty of selecting purely for growth, and the associated decline in growth rate likely applies to many other experiments featuring directed evolution in bioreactors. Nonetheless, the pronounced growth rate increase between 19,000 and 60,000 generations indicates that our system comes close to selecting purely for maximization of exponential growth rate. The repeated repair of MG1655’s “domestication scars” is a clear example of this: while presumably advantageous in most environments, these reversions seldom appear in other adaptive laboratory evolution experiments, suggesting that only thorough selection for growth rate consistently elicits them. This experiment is also unique in the predominance of point mutations over large rearrangements, reflecting a regime dominated by replication errors rather than time-dependent DNA damage. Combined with the lack of spatial and temporal structure, this makes it more interpretable as it enables the observation of specific aspects of the evolutionary process in isolation. Consequently, this experiment shouldn’t be seen as a realistic model of bacterial evolution in the wild. At the current pace, reaching a million generations becomes feasible within decades. Looking forward, we provide the evolved strains to the scientific community as a resource for understanding the inner workings of *E. coli* and the selective pressures that engendered them.

## Methods

### Growth conditions

The long-term evolution of *E. coli* in a turbidostat is performed in a machine built *in situ* in a custom-made warm room maintained at 37°C. 10-ml cultures are cultivated in 25-ml borosilicate glass tubes with regular exchange of head-space air. Populations are maintained in an optical density (OD600) range between 0.01 to 0.1 (equivalent to approximate population sizes of 1 × 10^8^ to 1 × 10^9^) through ∼2-fold in-place dilutions and ∼10-fold dilutions during inter-reactor transfer. Additional technical details about the evolution machine are available in Supplementary Note 1.

The growth medium, Tryptic Soy Broth or TSB (BD Bacto), was chosen to maximize the growth rate of the ancestor. Unless stated otherwise, all characterization experiments were conducted at 37°C in TSB prepared according to the same recipe as the evolution medium.

### Strains and barcoding

The ancestor is strain VH1000, a close variant of MG1655 in which the *pyrE* defect is repaired and *lacI*/*lacZ* are deleted [63].

Populations were barcoded after it became apparent that cross-contaminations had occurred, near 35,000 generations of evolution. Genetic barcodes were integrated into the HK022 phage attachment site of *E. coli*. This was done first by amplifying the pIT5-KH vector [64] with one primer containing the barcode on one side (V157 to V171, for lineages A to H respectively) and V172 on the other side (Supplementary Note 5). The PCR products were then circularized with the New England Biolabs KLD enzyme mix for blunt-end ligation, to form the barcoding plasmid series.

When transformed into *E. coli*, the barcoding plasmids self-integrate into the phage HK022’s attachment site (attB sequence GCACTTTaggtgaaAAAGGTT, between torS and torT). After integration, the plasmid backbone was excised from the chromosome, by transforming the cells with pE-FLP, a plasmid that constitutively expresses a flippase [64]. This plasmid is thermosensitive and was cured by growing the cells at 37°C.

The barcodes are the following:

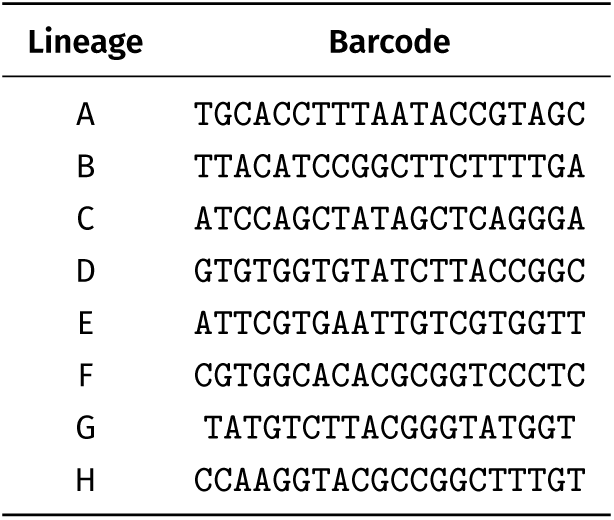

This makes it possible to check for cross-contaminations by PCR followed by gel electrophoresis. The presence of the expected strain can be confirmed using one primer annealing to its barcode (ID-A to ID-H), and one primer common to all lineages (ID-EC) (Supplementary Note 5). The absence of contamination can be checked using ID-EC along with a mix of the 7 other barcodes, such that any cross-contamination from any other lineage would produce an amplicon.

### Culture preparation for characterization

Unless stated otherwise, the phenotype measurements were done on samples from entire populations, which typically contain a mixture of genotypes. This prevented us from starting replicates from separate colonies. Instead, we inoculated replicate cultures several times from frozen stocks, then had the replicate cultures grow to stationary phase in 96-deep-well plates. The cultures were then diluted to obtain exponential growth, then kept in exponential phase by further dilution for at least ten generations before the measurements (corresponding to a >250,000-fold total dilution).

### High-resolution growth curves

Absolute growth rates were determined by recording full growth curves in custom-made optical-density readers. These readers hold 15mm-wide borosilicate tubes inclined at 45° and are installed in a 37°C shaker with 220 rpm agitation.

Pre-heated glass tubes containing 5 ml of TSB were inoculated with 2 μl of exponentially-growing cells (2,500-fold dilution) then placed in the OD-meters to record optical density. The first 45 to 120 min of the curves were discarded, corresponding to the time necessary for the shaker’s temperature to equilibrate perfectly, the OD readings being very sensitive to temperature. The transmitted light was then recorded every 10 s and converted to optical density, using a calibration curve based on serial dilutions of *E. coli* MG1655.

Outliers were removed by calculating the difference between each point and a 25-sample median-filtered version of the curve. We then calculated a local z-score for each point using a 5-sample window, and discarded points with a z-score above 3.

The 2,500-fold dilution means the growth curve starts from very low densities (OD below 4×10^-5^), enabling us to estimate the blanks (optical density without cells) *in-situ*. To estimate blanks, we fit an exponential curve Blank + 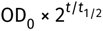 to the initial datapoints (raw OD below 0.05). Then, using this blank value, we subset the data with an adjusted OD between 0.01 and 0.1, and fit an exponential to these 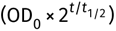. This ensures the range of data that is used for fitting is consistent across cultures, even if they have different blank values.

To measure the dynamics of growth beyond the 0-0.1 OD range, we estimated OD and instantaneous growth rates using an Extended Kalman Filter. The filter tracks a two-dimensional state vector consisting of OD and growth rate, assuming exponential growth between measurements according to OD(*t* + Δ*t*) = OD(*t*) × 2*^r^*^Δ*t*^, where *r* is the growth rate. The state transition model allows the growth rate to drift over time with a process noise variance of 10^-8^. Initial conditions were set to the values obtained above for the 0-0.1 range. Initial state uncertainties were set to 10^-8^ for OD variance and 1.8×10^-7^ for growth rate variance. Measurement noise variance was set to 10^-5^, based on the noise observed during preliminary testing.

Using this method, we were able to achieve highly consistent quantitative measurements on different days (Extended Data Fig. 2).

### Motility

For all evolved lineages, 5 μl of exponentially-growing culture were deposited on a microscope cover-slip, immediately imaged in phase contrast, and the cells were visually inspected for motility. For all tested conditions, this was repeated for at least three biological replicates. In the case of the ancestor, the majority of the cells were motile, with clear directional motion. For all evolved lineages 15,000 generations and beyond, we observed a drastic reduction in motility. In most cases, all cells were completely immobile. For a few lineages, a small minority of cells still exhibited directional motion – motility was then considered “reduced”. As confirmation, for lineages A and F, we performed a soft-agar motility assay (Extended Data Fig. 6). 2 μl of exponentially-growing cultures was deposited on LB plates containing 0.2% agar, and incubated at 37°C for 8 hours prior to imaging.

### Adhesion

To assess the cells’ propensity for surface adhesion, we used crystal violet staining. Exponentially-growing cultures were prepared as above, then diluted 40-fold in 96-well plates. We measured optical density of the cultures using a Tecan Infinite 200 Pro plate reader. When the cultures reached a median OD of ≈0.15, we took the plate out, removed the liquid phase, thoroughly rinsed the wells with water, and added 30 μl of 1% crystal violet solution (Sigma-Aldrich) to each well. The plate was tilted in all directions to ensure even staining, then the excess dye was thoroughly rinsed with water and the plate was left to dry overnight. Finally, 200 μl of methanol was added to the wells and absorbance at 570 nm was measured on a BioTek Synergy H1 plate reader. Wells with an absorbance above 0.5 were diluted 10-fold and measured again. The final readout was then divided by the OD of the culture at the time of staining to account for differences in cell density, after subtracting the blank value from methanol wells with no cells.

### Cell morphology

Prior to imaging, the cells were fixed with 4% formaldehyde in 96-well plates. For exponentially-growing cells, 100 μl of OD 0.1 cultures in TSB were added to 100 μl of 8% formaldehyde. For stationary-phase cells, cells at OD 0.1 were left to grow for 15 more hours, then 2 μl were added to 198 μl of 4% formaldehyde. In both cases, the formaldehyde was diluted from 37% in TSB to minimize osmotic shocks, and all liquids were kept at 37°C. The plates were incubated for 30 min to allow for cell fixation, then 4 μl of each sample were dropped on 1.5% agarose pads where they were left to dry for 15 min.

The cells were then imaged using an inverted phase contrast microscope (Nikon Ti2) equipped with a 100× oil immersion objective (Ph3, pixel size: 64 nm). For each culture, 36 fields of view were acquired using NIS Elements AR. Fields of view hidden by bubbles were identified from their background: fields with a mean background intensity above 12,000 or a background standard deviation above 4,000 (raw 16-bit intensity) were discarded entirely (11%). The images were segmented with Omnipose [65], using the *bact_phase_omni* model with the mask threshold set to −1.5. The quality of focus (sharpness) for each cell was assessed by calculating the standard deviation of the spatial gradient magnitude of pixel intensity 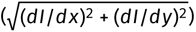 within the bounding box of the cell expanded by 5 px. Cells were accepted if they had a sharpness score between 175 and 750.

Cells length *L* and width *W* were estimated from object area *A* and perimeter *P*, assuming a cylindrical cell with two half-spherical poles:

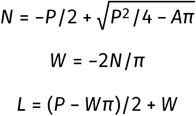

Particles with a width below 0.8 μm, an object area below 1 μm², or a solidity (area/convex area) below 0.8 were excluded. All objects in contact with more than two other objects were also excluded (pairs of cells were kept, as they often corresponded to one cell in the process of dividing).

### Stationary phase survival

Exponential cultures prepared as above were left to grow until all of them were well into the stationary phase plateau (15h after OD 0.1), then transferred into a deep-well 96-well plate. 80 μl of each stationary cultures was transferred to an opaque assay plate and cell viability was measured using the BacTiter Glo assay (Promega), according to the manufacturer’s instructions. Briefly, the plate was left to cool down to room temperature, then 80 μl of the reconstituted BacTiter reagent was mixed into the 80 μl of culture samples, and the time at which the reagent was added was recorded. Since the BacTiter-Glo assay can be very sensitive to timing, the 8 measured strains were handled at the same time and mixed in the same way in one multichannel-pipette movement. This was repeated three times for the three groups of biological replicates. Bubbles were eliminated by placing the plate in a vacuum chamber for 2-3 minutes, then bioluminescence was measured using a BioTek Synergy H1 plate reader (135 gain, 4.5mm height, 0.6s integration, fiber mode). The measurement was repeated every minute with orbital shaking between measurements. As a readout, we used the signal measured 22 min after the reagents were mixed, corresponding to the time it took for the ATP standards to reach a plateau. This procedure was repeated every 24 hours over 3 days. For each replicate, the signal was normalized to its value at the onset of stationary phase (day 0). Area under curve is calculated with the trapezoidal rule, and divided by the mean area obtained for the ancestor.

### Genomics

#### DNA sequencing

To obtain the populations’ metagenomes, approximately 50 μl of frozen sample was inoculated to 2 ml of TSB and grown to early stationary phase. We then centrifuged the cultures, discarded the supernatant, and snap-froze the pellets in liquid nitrogen.

Samples were shipped to SeqCenter (USA) on dry ice for Illumina sequencing. Cell pellets underwent DNA extraction utilizing the ZymoBIOMICS DNA Miniprep Kit. Library construction employed the Illumina DNA Prep kit, which combines tagmentation and PCR-based methods, along with custom IDT 10bp unique dual indices (UDI), targeting an insert size of 280 bp. Sequencing was conducted on an Illumina NovaSeq X Plus platform across one or multiple multiplexed shared-flow-cell runs, generating 2×151bp paired-end reads. Bcl-convert (v4.2.4) was used to perform demultiplexing, quality control, and adapter trimming.

The raw sequencing reads were processed using Breseq (v0.39.0) [66]. To identify genetic variants, track them between samples, and remove sequencing artifacts, we used a custom pipeline described in detail in Supplementary Note 3.

#### *fimS* orientation analysis

Sequencing reads containing the *fim* switch (*fimS*) were extracted from the raw sequencing results and oriented using a custom Python pipeline. For each evolved population, reads were first pre-screened for the presence of inverted repeat (IR, 5’-TTGGGGCCA-3’) at the *fim* switch boundaries, accounting for previously identified variants, in both orientations. Reads that passed the pre-screening were aligned to both orientations of the *fim* switch using pairwise local alignment (Biopython’s PairwiseAligner), using the *fim* switch region flanked by 150 bp upstream and downstream context sequences as references. Local alignments were scored with the following parameters: match score = +1, mismatch penalty = −1, and gap penalty = −3. Reads were considered valid hits if they achieved an alignment score >130 against either reference sequence. At this step, we identified and recorded all the sequence variants relative to the reference, including SNPs and insertions/deletions.

We then determined the frequency of each orientation, as well as the frequencies of the mutations using R and Dplyr. Only reads with at least 4 high-quality base pairs on each side of the IR were taken into account. Then, for each mutation, we divided the number of times it was detected by the number of reads in the right *fimS* orientation that covered the mutation position, to obtain the frequency of each mutation within each *fimS* orientation.

Samples were drawn from the planktonic fraction of the sending reactors after transfer, then grown for another cycle before sequencing – possibly altering the On/Off fractions in a systematic but consistent way. Consequently, these measurements reflect relative changes in adhesion propensity throughout evolution rather than absolute values.

#### Prophage counting in the populations’ chromosomes

The prophage was first identified by mapping the unmapped reads from Breseq to the genomes of candidate phages that use *fhuA* as an entry point (T1, T5, Φ80). After finding Φ80’s sequence in the metagenome of population D at 12,500 generations (ED05), we ran Breseq again on all samples, this time providing both *E. coli*’s MG1655 and phage Φ80’s genomes as reference sequence. This revealed that the prophage could be integrated in three different locations, near the genes *yciI*, *glgS* and *yeeJ*.

As the junction-based evidence from Breseq is noisy and does not provide information about the frequency of free phage genome among the reads, we ran a custom pipeline to find reads specifically mapping to the junctions. We scanned the reads for 3 motifs, corresponding to the 3 identified attachment sites (TGGTTTCACTGAAACGTGTTCATAG, AGACTTTCTCTTCCAGAACTTCTCT and GAGTGTTCCATTCGGGGCACTCTTT). We also searched for the sequence TGTCATTTGGCATATTACGAACAAT, which corresponds to the point where the phage genome circularizes, to estimate how many reads come from the free phage. We also collected the 30-bp directly upstream of these sequences to determine for each read whether the phage was present or not, discarding reads that contained fewer than 30-bp upstream of the motifs.

#### Multiplicity analysis

The analysis presented in Extended Data Fig. 4 is similar to that in Figure 5 of Good et al. [12]. For intragenic regions, the analysis excluded synonymous SNPs. We also excluded the recurring mutations in *prfB*, *rpsG* and *glyQ* (Fig. 2F), as they would otherwise inflate the apparent degree of parallelism in a way that is not particularly informative. For intergenic regions, we excluded the *fimS* mutations for the same reason.

To quantify the degree of parallelism that would be expected by chance, notably due to the fact that some genes/intergenic regions are larger than others and would therefore receive more mutations, we ran 10,000 simulations where mutations are sampled from a multinomial distribution, where each region is sampled with a probability proportional to its size on the chromosome. We then calculated the median number of regions with multiplicity equal or greater than *m* as a function of *m*, as well as the 5% and 95% percentiles (shaded area in Extended Data Fig. 4).

The same analyses were repeated separately for variants attributed to a hyper-mutator background (*mutS*(G696E) or *mutL*(Δ6)). As the pMutS allele in population D only causes a modest increase in mutation rate, it was included among the non-mutators.

#### Enrichment analyses

To calculate the enrichment levels presented in Fig. 2CDE, the mutation rate for each mutator background was estimated as the slope of the total mutant allele frequency (*M*(*t*)) over time (in thousands of generations). When multiple mutator backgrounds coexisted in the same sample (e.g. when a mutator clade had not reached fixation yet), *M*(*t*) was calculated separately for each clade and divided by the clade’s fraction of the population, ignoring clades that made up less than 10% of the population. Finally, we fit a linear model *M*(*t*) = *M*(0)*_pop_* + *μt*, assuming the same slope for each mutator allele, but allowing for different intercepts for different lineages.

The fraction of mutations in promoters was estimated using the *E. coli* promoters dataset from RegulonDB [67]. To determine which mutations affect essential genes, we used the dataset from Goodall et al. [68], constructed using high-density transposon-insertion site sequencing. Genes labeled as “unclear” in this dataset (including e.g. ribosomal RNAs) were considered to be essential. Regions that affect multiple genes (intergenic or overlapping genes) were considered to “affect essential genes” if at least one of the affected genes was essential.

### Phage isolation and identification

To recover particles of the mutant phage from the fossil record, we first inoculated 50 μl of frozen sample (ED05) into 2 ml of TSB. After overnight growth at 37°C, we removed the cells by centrifugation and 0.22 μm-filtration. The filtrate was plated on LB-agar plates with a layer of 0.7% top agar containing exponentially-growing MG1655 *E. coli* (200 μl of filtrate per plate). The plates were incubated at 37°C overnight to allow for the formation of plaques. Agar extracted from these plaques was inoculated into exponentially-growing liquid cultures of VH1000, allowing the phage to lyse the population. After 4h, the cultures were cleared, and the lysate had a phage titer of > 10^11^ PFU/ml.

Phage DNA was extracted from the lysate using the Invitrogen Purelink viral RNA/DNA mini kit [69]. The DNA was sequenced by Primordium using the PCR sequencing service. The sequence was mapped to the reference Φ80 genome with a custom Python script.

### Measurement of phage production

Exponential cultures of the strains of interest were prepared in our custom OD-meters, in the same way as for growth rate measurement, and OD was monitored every 5 seconds. When the optical density of the cultures reached 0.1, 500 μl of culture were immediately added to 30 μl of chloroform, thoroughly vortexed, centrifuged and stored at 4°C. Once all the samples were processed, the extracts were diluted 4-fold in PBS five times, and 4 μl of each dilution were plated on LB/top agar containing exponentially-growing MG1655. The next day, we counted the plaques, using the dilution that gave the maximum number of plaques that could still be counted.

### Chromosome replication dynamics

Exponential cultures were prepared as above. The cultures were diluted in 10 ml of TSB, then, after mixing, divided into two 5 ml cultures and grown in parallel in the same shaker. One tube was used to monitor OD in the OD-meters. When OD reached 0.05, the content of the second tube was immediately centrifuged at 4°C, the supernatant was discarded and the pellet snap-frozen in liquid nitrogen. We left the first tube to grow in the OD-meter to determine the exact growth rate at the time of harvesting. The frozen pellet was sent for sequencing using the same procedures as the metagenomic samples, with a 400X depth.

The sequencing reads were aligned to a reference genome modified to incorporate the Φ80 prophage in the primary site (near *yciI*) using Breseq. The genome coordinates were centered on the origin of replication (original coordinate 3,925,860), with positive and negative values corresponding to two arms extending to the terminus (original coordinate 1,620,000). The *lac* operon deletion and the Φ80 prophage were also accounted for. Based on read counts, we identified a 235,000-bp chromosomal inversion in population F, due to recombination between two highly-similar insertion sequences (*insH9* and *insH10*). It was also accounted for in the analysis of replication dynamics.

The read counts were obtained from the Breseq coverage files. The processing of read counts was done using a custom Python script, based on Huang et al. [47]. Outliers were removed by applying a 100-kb-wide rolling mean with periodic boundaries, and excluding the 1% of points farthest away from the local mean. Filtered read counts were then smoothed with a 200-kb-wide periodic mean filter. The time between replication initiation and the replication of locus *i* was calculated as *L*(*i*) = *t*_1/2_/ log 2 ∗ log *n_ori_*/*n_i_*, where *t*_1/2_ is the culture’s doubling time and *n_i_* is the smoothed read count. The total chromosome replication time is then *L*(terminus). The replication fork velocity was estimated as a finite difference over a 100-kb window, d(position)/d(L(position)) evaluated between positions 50 kb apart, accounting for the direction of replication on each arm. Velocities within 50 kb of the origin and of the terminus were discarded, as the coverage gradient reverses there and the finite difference is not meaningful. For plotting, velocities were averaged in 5,000-bp bins.

## Attributions

Conceptualization: J.P., S.Y., A.V. Software: S.Y., A.V. Investigation: A.V., S.Y. Formal analysis: A.V., A.P., H.S. Writing – original draft: A.V. Writing – review & editing: A.V., S.Y., A.P., H.S. Funding acquisition: J.P. Supervision: J.P.

## Acknowledgment

We thank Steph Badger, Christa Carceo, HMS facilities operators and custodians.

## Data availability

Code for generating the figures and genetic variants datasets are available at https://github.com/Antovigo/Perpetual_exponential_growth.

## Extended data figures

**Extended Data Figure 1.**
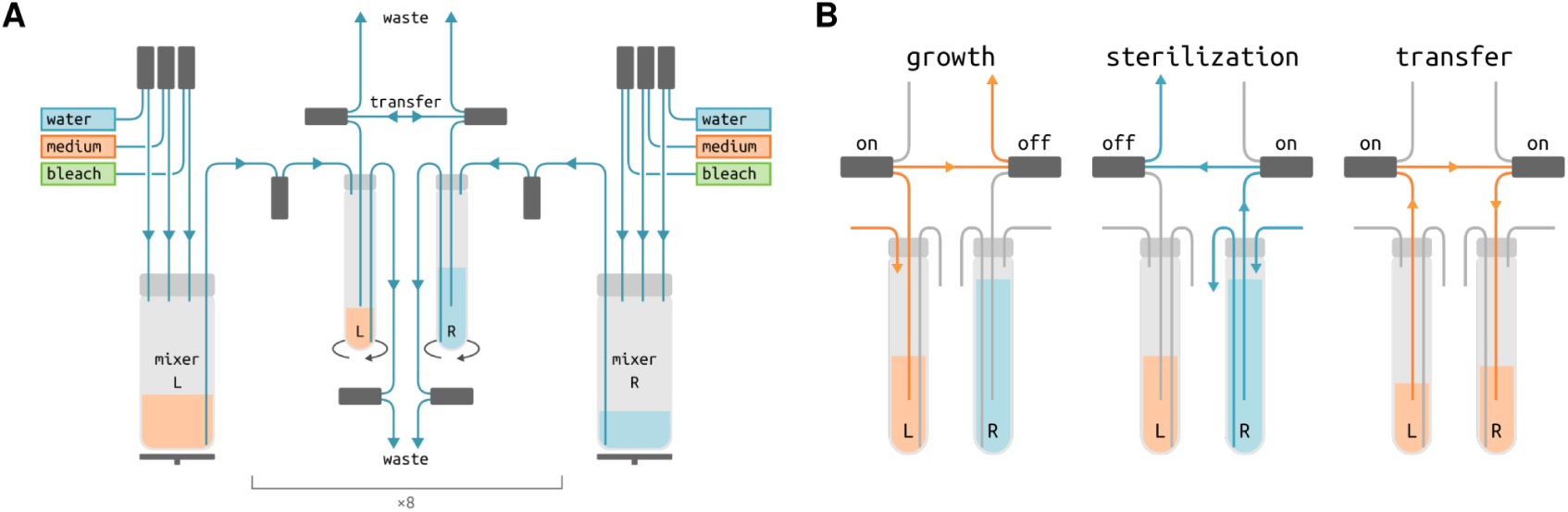
Design of the two-chamber turbidostats used for long-term evolution. **A:** Overview of the liquid-handling layer of the evolution machine. Dark gray rectangles denote solenoid valves. The pressurized air circuits and electronics are not shown. L: left, R: right. **B:** Live cultures are regularly transferred between two reactors, while circulating bleach sterilizes every part of the machine that is ever exposed to bacteria.

**Extended Data Figure 2.**
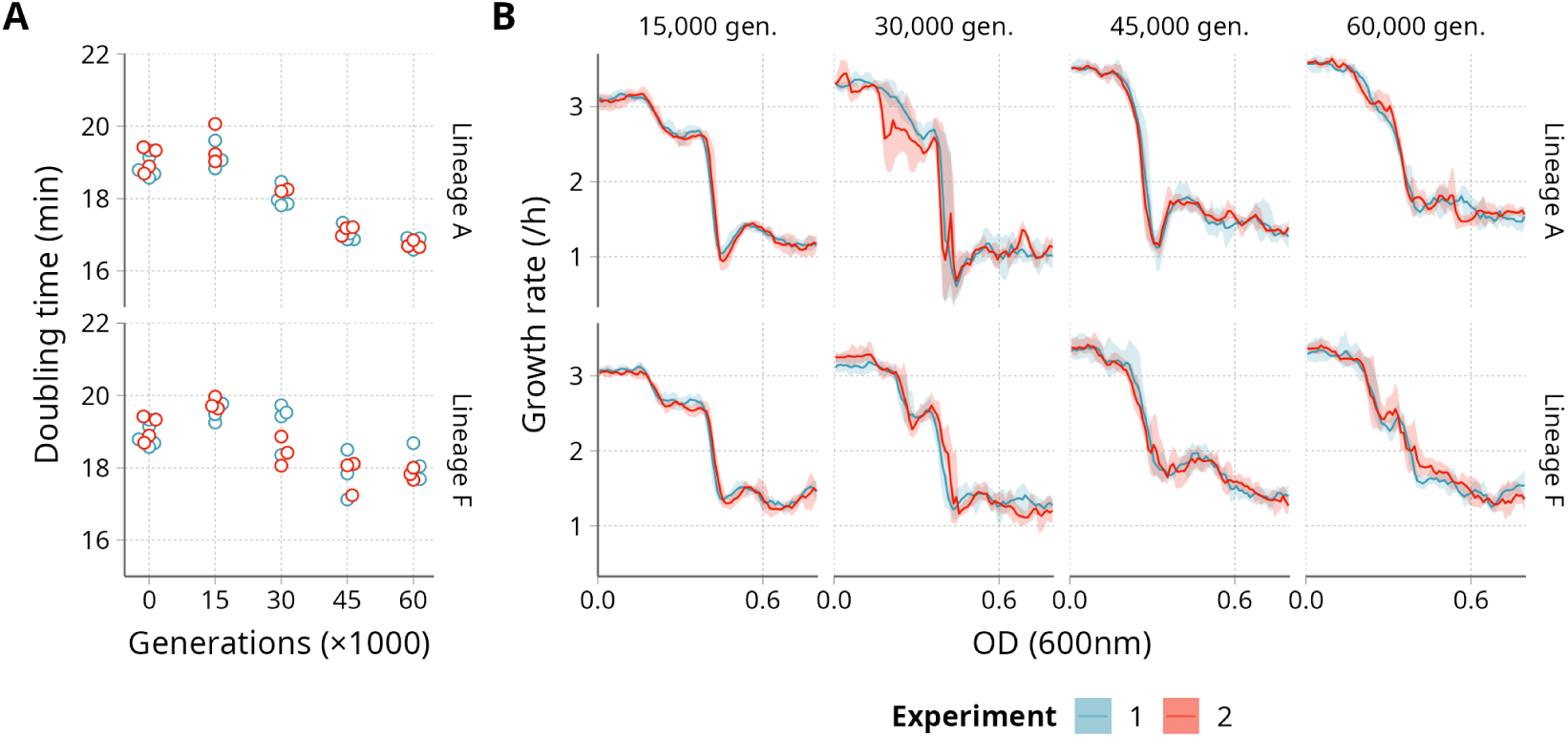
Reproducibility of growth curves in external OD-meters. The same populations (A and F at different timepoints) were measured in two experiments, more than three weeks apart, in different batches of medium. **A:** Doubling times in the [0,0.1] range of optical densities. Points are biological replicates. **B:** Apparent growth rates throughout the growth curves. OD: Optical density. The line and shaded area represent the minimum, mean and maximum of 3-4 biological replicates for each set of experiments.

**Extended Data Figure 3.**
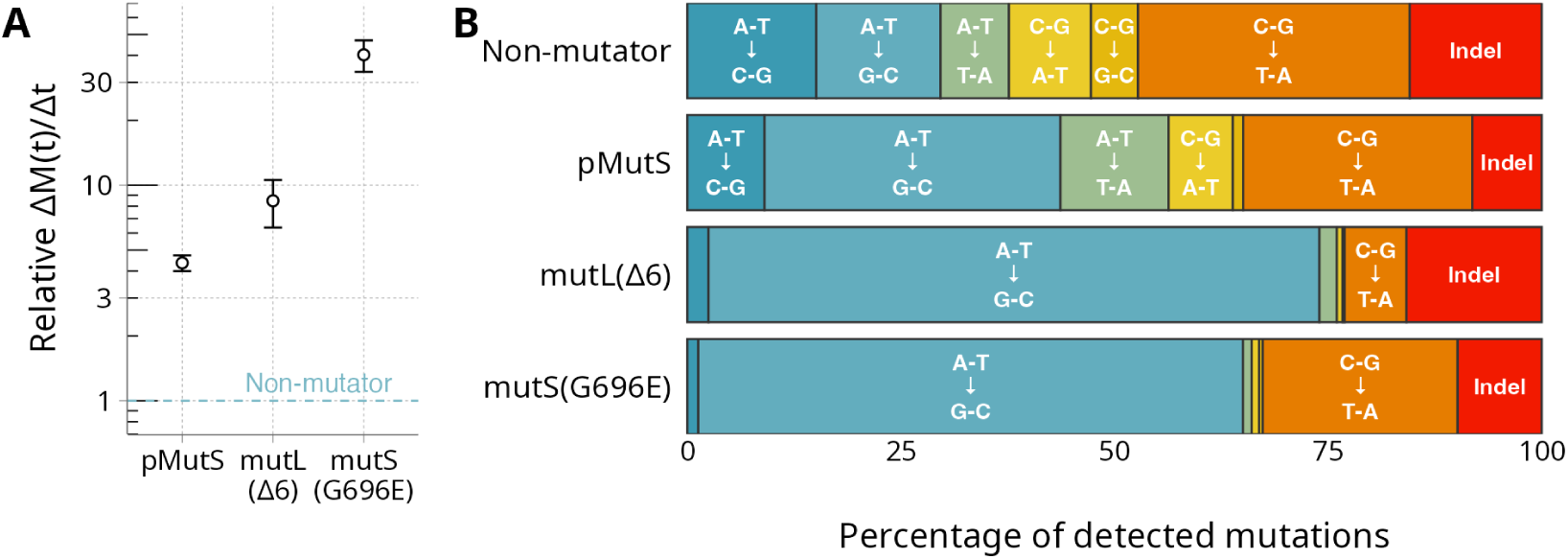
Mutation rates and spectrum of the different mutator backgrounds. **A:** Mutation rates estimated as the slope of *M*(*t*), the sum of frequencies of derived alleles, over time *t*, in thousands of generations. Error bars show the standard errors from a linear model. **B:** Fraction of different substitutions detected in each mutator background. Indel includes all insertions/deletions.

**Extended Data Figure 4.**
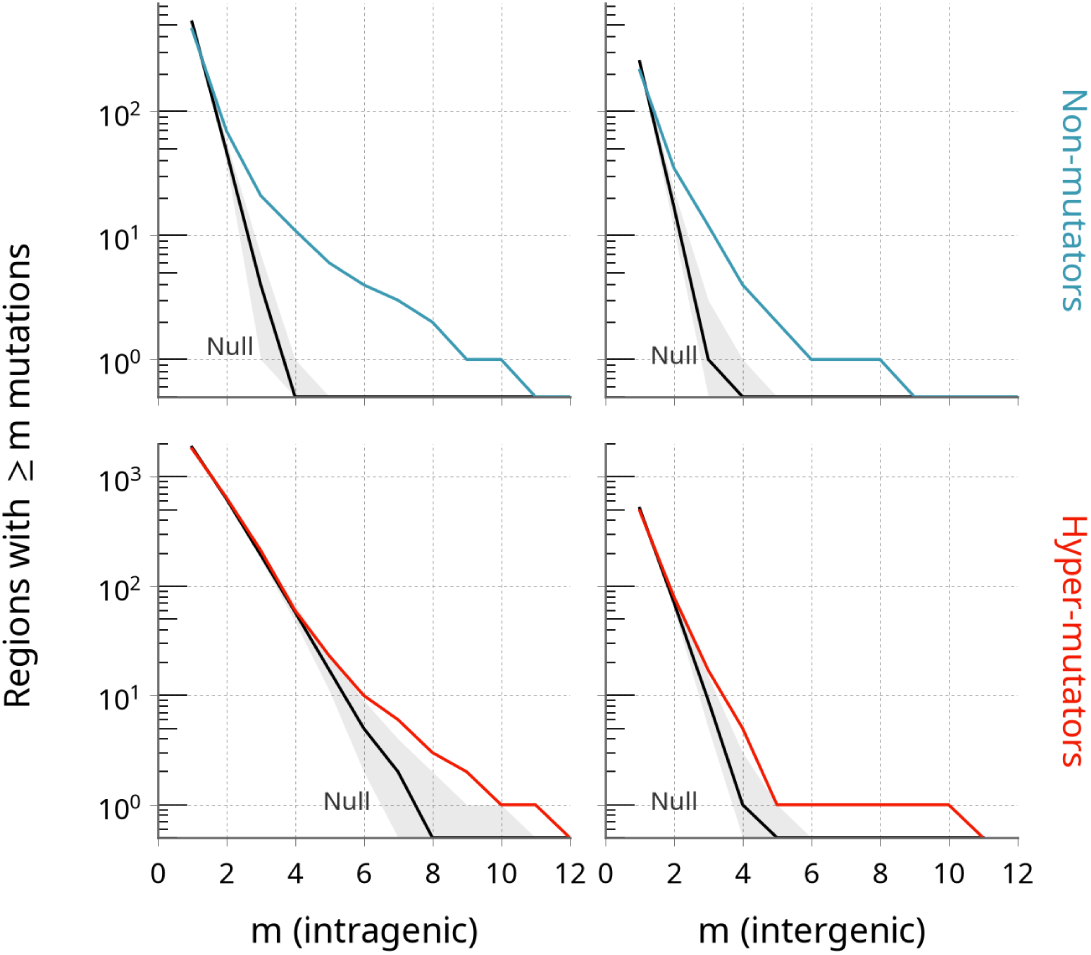
Parallelism within the experiment. Cumulative distribution of multiplicities (the number of mutations *m* in some region of the genome), compared to a null distribution (grey) obtained by randomizing the mutations’ positions across the genome (n=10,000). Shaded area: 5- and 95-percentiles of the null distribution.

**Extended Data Figure 5.**
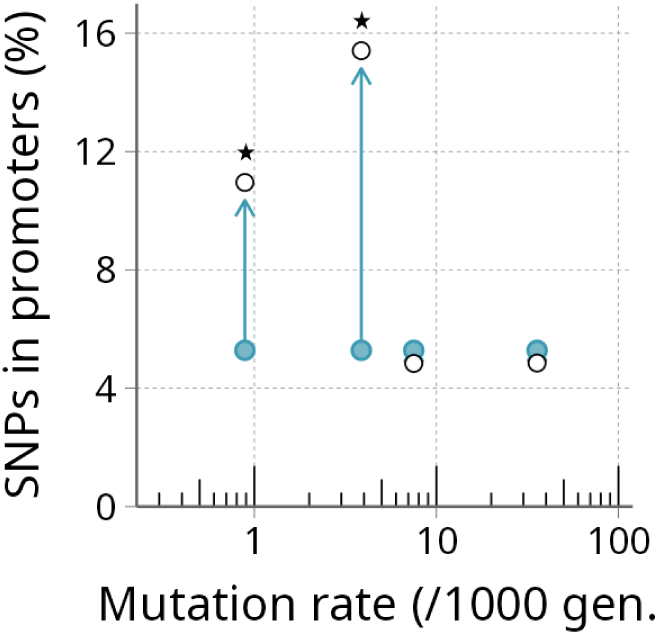
Enrichment of mutations in promoter regions. Hollow black points represent the observed fraction of mutations, solid blue points represent the fraction of the chromosome that is annotated as a promoter region. The star indicates significance of an exact two-sided binomial test at 5% after Holm-Bonferroni correction.

**Extended Data Figure 6.**
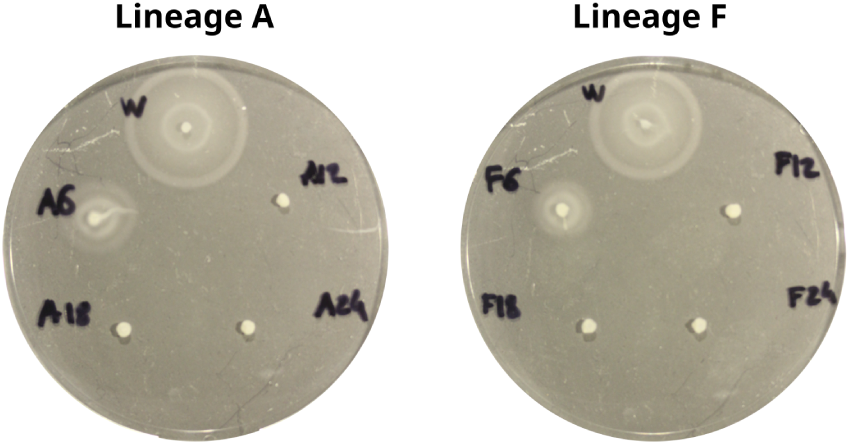
Picture of rings formed by motile cells on 0.2%-agar after 8 hours of migration. The ancestor (”W”) is on top, followed by evolved populations at 15,000 (”6”, top left), 30,000 (”12”, top right), 45,000 (”18”, bottom left) and 60,000 (”24”, bottom right) generations, for lineages A and F.

**Extended Data Figure 7.**
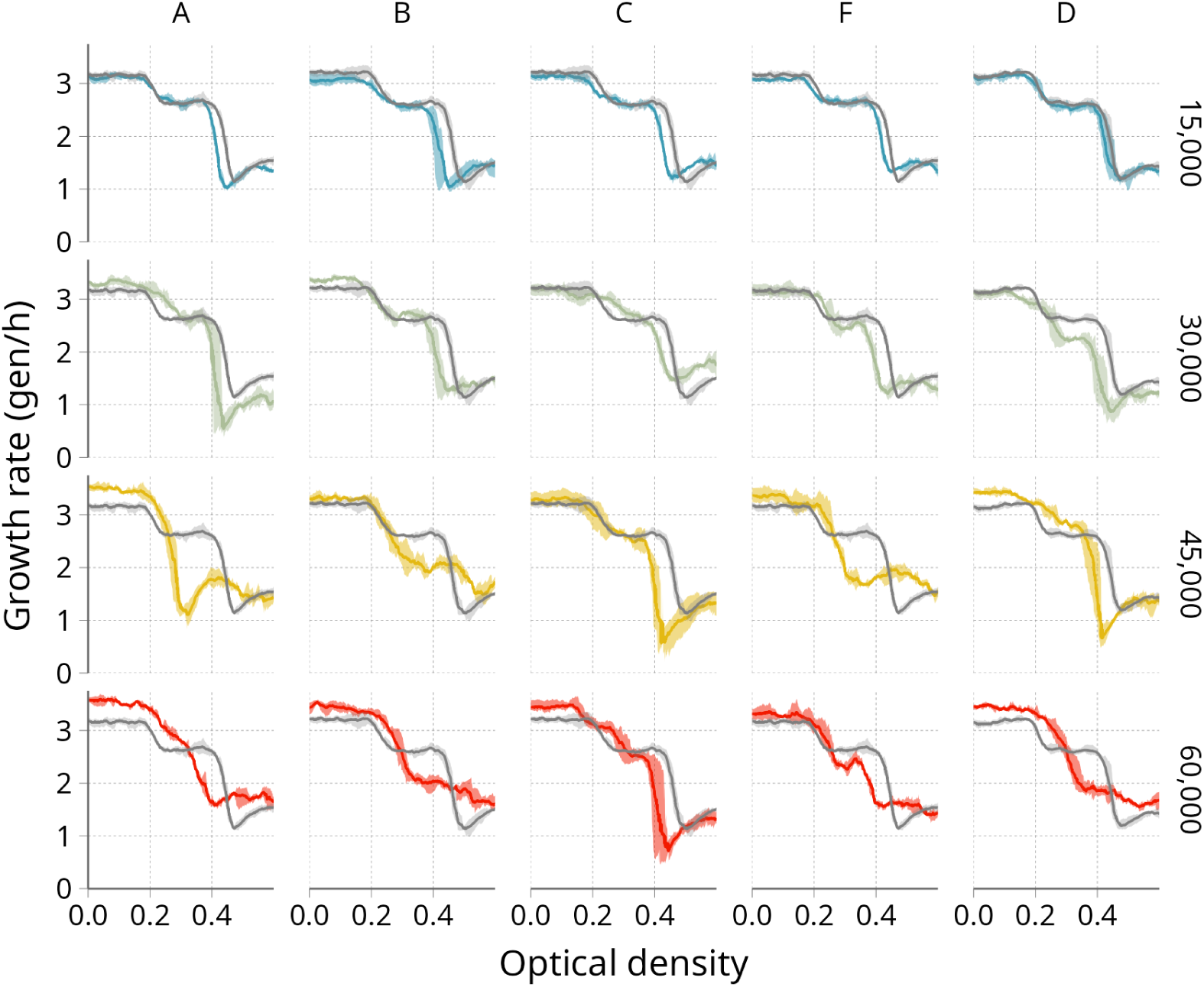
Apparent instantaneous growth rates throughout the growth curve, for lineages A,B,C,F,D, at different points during evolution. Gray lines represent the ancestor. The shaded area represents the mean, maximum and minimum of at least 3 biological replicates. Lineages are arranged horizontally, and generations vertically, with the most recent 60k-generation strains shown at the bottom. These experiments were run in 3 batches, each with its own copy of the ancestor (A and F, B and C, D). Each strain is compared to the ancestor’s curve from the same batch.

**Extended Data Figure 8.**
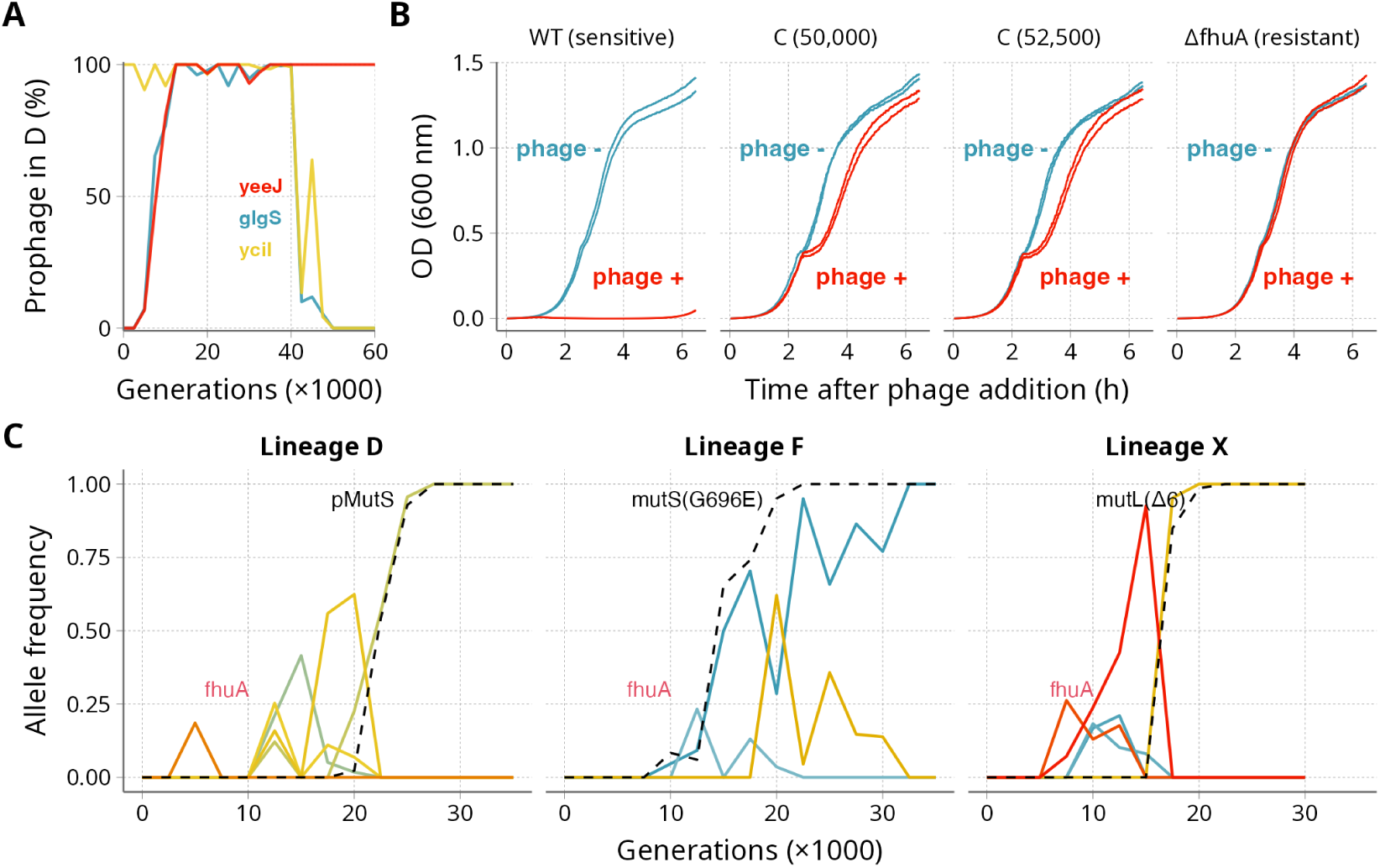
Long-term fate of the Φ80 prophage. **A:** Fraction of Φ80’s three alternative insertion sites that is occupied by the prophage over time in population D. No prophage was ever fixed in the *yeeJ* or *glgS* sites for populations other than D. **B:** Sensitivity to the isolated lytic phage for the ancestor VH1000 (WT), population C at 50,000 and 52,500 generations, and the Φ80-resistant VH1000 Δ*fhuA*. A drop in the OD curve compared to a phage-free control indicates that part of the population is still sensitive. **C:** Allele frequencies over time for mutations in *fhuA* (color), compared to hypermutator alleles (dashed black line). Lineage X is the population that occupied reactor E until 30,000 generations, before being displaced by a descendant of F (Supplementary Note 3).

**Extended Data Figure 9.**
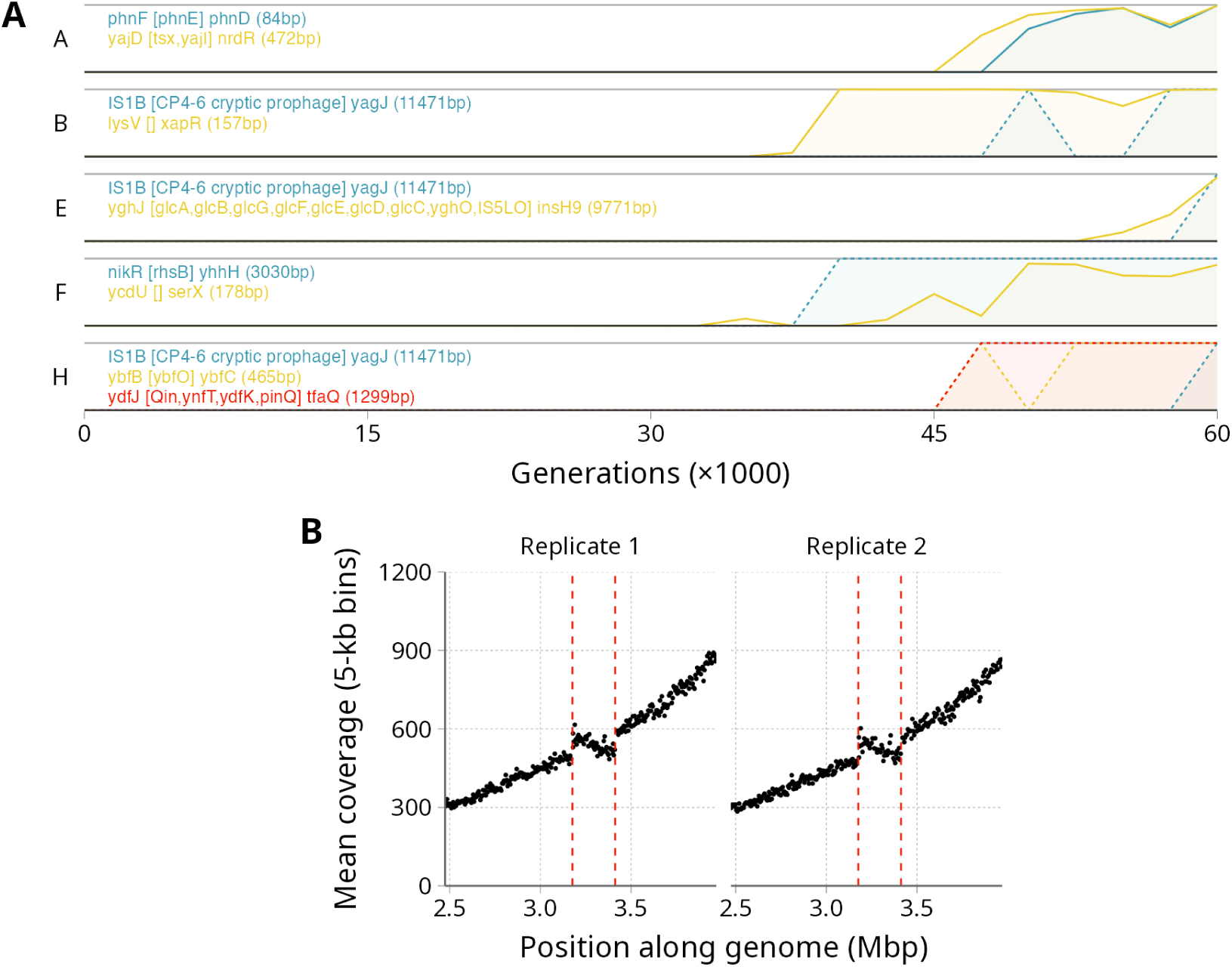
Detected structural variants in the experiments. **A:** Allele frequencies for the 11 deletions >30 bp that eventually reached fixation, detected from new junctions (solid lines) or missing coverage (dashed lines). Note that missing coverage can only detect fixed mutations, which is why some deletions apparently disappear and reappear. Square brackets indicate genes disrupted by the deletion (if only partially). Outside the brackets are the previous and next intact genes. Lineages C, D and G had no deletions. **B:** Sequencing read counts along the chromosome, in 5-kbp bins, for two replicates of F at 60,000 generations growing exponentially, revealing a 235-kbp inversion. Dashed red lines represent the two *insH* genes between which the recombination occurred.

## Supplementary Note 1 - Description of the evolution machine

### Fluidics

We selected all the components used in the machine for their resistance to bleach and long-term exposure to heat. The flexible parts of the tubing are made of platinum-cured silicone (Saint-Gobain Tygon, US Plastic Corp.), while the rigid parts are made of PEEK (Trajan Scientific or Cole-Parmer) or glass. The different pieces of tubing are connected to each other via fittings made of polypropylene, PVDF or PEEK.

The pressurized air lines are made of 1/8” rigid PVC tubing. After filtration through a 0.2 μm Whatman Polycap TC filter (Cytiva), air pressure is maintained at 10 psi (mixing bottles and supply tank) or 20 psi (reactors) with a set of compressed air regulators (McMaster-Carr). As each set of 8 reactors receives air pressure from the same air supply, each reactor’s air line is isolated from the rest using inline 0.2 μm hydrophobic syringe filters, preventing cells from moving from one reactor to the next through the air lines. Two filters are mounted in parallel on top of each reactor, greatly reducing filter clogging by liquid droplets.

After experimenting with peristaltic pumps and pinch valves in early prototypes, it appeared that none of these can withstand long-term continuous operation. As a result, the evolution machine is entirely actuated by air pressure, where both the pressurization and the liquid handling are controlled by PEEK-coated, low-dead-volume solenoid valves (SMC). These valves are controlled through three electro-mechanical relay interfaces (USB-ERB24, Measurement Computing Corp) using a custom C-sharp software package.

### Supplies

All consumables (medium, bleach and water) are handled automatically by two scale-operated mixing bottles (Extended Data Fig. 1A, Extended Data Fig. 10), one for each set of reactors. These bottles are mounted on scales re-wired to be connected to the computer through a Wheatstone-bridge-based interface (Phidgets). This allows to deliver precise amounts of liquid to the individual reactors by monitoring weight over time and opening/closing the valves accordingly. In addition, the mixing bottles are equipped with a tube connected to the pressurized air input, that ends with a ring of pierced tubing. This is used to send air bubbles through the mixing bottles’ contents, to mix the liquid and oxygenize the medium.

A typical batch of medium allows the machine to run for about 4 weeks. The stock of concentrated medium is kept in a 4°C refrigerator to minimize degradation. To replenish the medium tank, we prepare a 10X-concentrated solution of medium, then transfer it to the machines’ reservoirs using sterile tubing including a 0.22 μm filter (Millipak 200/PVDF or Cobetter Bricap/PES). Water is stored in a 60 L pressurized tank replenished with filtered tap water. The self-sterilization cycles use bleach (Clorox) mixed with water for a 10% final concentration. Additional 0.2 μm Millipak 200 sterilizing filters with hydrophilic PVDF membranes are included between the consumable tanks and the mixing bottles.

### Reactor design

Each of the 16 reactors consists in a 25-ml borosilicate culture flask with an airtight silicone cap. The culture volume is 10 ml, for a population size of about 5×10^8^.

Reactors are equipped with 4 input/output tubes (Extended Data Fig. 1, Extended Data Fig. 10):

- A pressurized air input,
- A liquid input coming from the mixing bottle
- An evacuation tube, going all the way to the bottom, used to remove liquid entirely
- A transfer tube, that only goes to an intermediate level within the reactor. The height of the tube is set so, when evacuating through this tube, only 5 ml of liquid will remain in the reactor. This allows to perform 2-fold dilutions, by first evacuating through the transfer tube, then refilling 5 ml of fresh medium. In addition this tube is also used to transfer liquid from one side to the other.

The 16 reactors are mounted on an orbital shaker (IKA KS-260) constantly shaking at 150 rpm. The moving parts are connected to fixed parts using flexible silicone tubing ensuring minimal friction.

Optical density is determined by transmittance spectrophotometry, which is suitable for the low range of ODs during which exponential growth occurs. The apparatus is similar to that used in the morbidostat setup [1]. In brief, each reactor is placed between an infrared LED (connected in series to 68 Ω resistors) and a photodetector. We record the voltage around 100 kΩ resistors connected in series to the photodetectors, and convert to digital using a USB-1616FS DAQ interface (Measurement Computing Corp). The optical density readings are regularly calibrated using a McFarland-like latex standard (Hardy diagnostics).

**Extended Data Figure 10.**
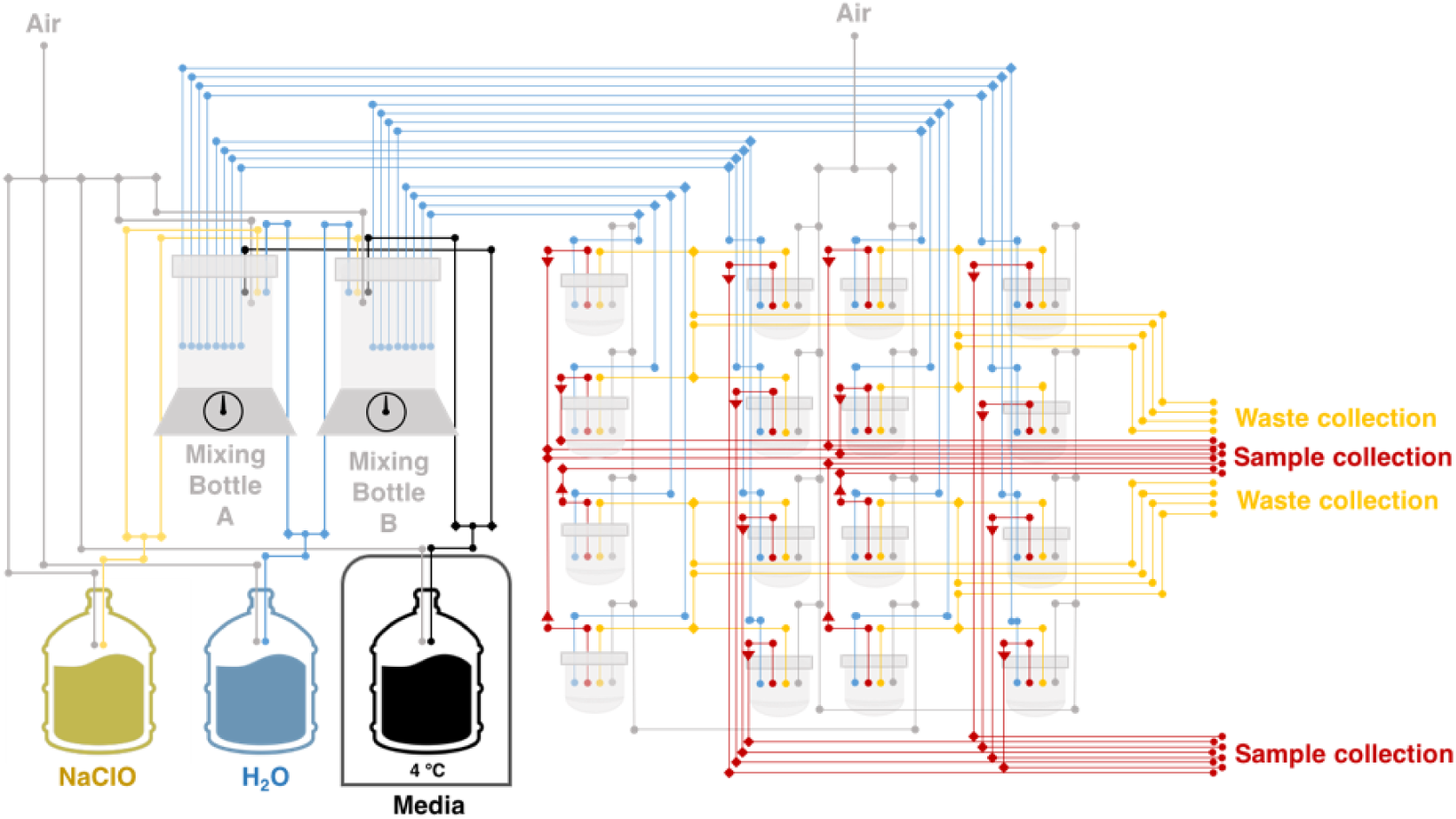
Illustration of all fluidic and gas connections in the machine.

### Sampling

Once every three days (roughly 250 generations), we take samples from the continuously-growing cultures. The samples are taken from the sending pole just after transfer, and before sterilization – this ensures that the sampling procedure does not disrupt the growing cultures. The samples are extracted with disposable syringes through Luer locks placed in the evacuation lines. For each population, 1 ml of exponentially-growing culture (OD between 0.1 and 0.2) is added to 1 ml pre-sterilized 50% glycerol in a cryotube. The cryotubes are then vortexed and immediately flash-frozen in liquid nitrogen, before being archived in a −80°C freezer.

## Supplementary Note 2 - Model of biofilm selection pressures

### Model Development

During each cycle (Fig. 1A) cells go through a series of dilutions and are then transferred to the other member of the reactor pair, at which point the next cycle begins. As a lineage’s fitness in this setup depends on both growth and survival through dilution and transfer, we need to consider how the experimental design shapes selection. During the process of dilution and transfer a critical feature that can impact a cell’s survival probability is whether it resides in the liquid/planktonic phase (in which case it *can* be removed from the reactor), or in a biofilm/adherent state (in which case it cannot be removed). These phenotypes have opposing effects during dilution and transfer; during a dilution it is favourable to stick to the reactor wall as this prevents removal, whereas during transfer if a cell is adhered to the wall it won’t move to the other reactor and is hence not propagated in subsequent generations. We refer to cells bound to surfaces as *attached* and those in the liquid state as *detached*.

We develop a simple model of this process which represents our experimental setup as consisting of a series of *n* dilution events followed by transfer. Throughout, growth rates are referenced to *μ*, the growth rate of detached (planktonic) cells. We parameterise attachment and detachment by the exchange parameter *q* = *k_detach_*/(*k_attach_* + *k_detach_*). When growth rates are equal, *q* is the equilibrium fraction of detached cells and 1 − *q* the equilibrium fraction of attached cells. The actual detached fraction, *r*(*t*), can differ from *q* after dilution or transfer, and unequal growth rates can shift its equilibrium, as considered below. We assume that the attachment and detachment rates, and hence *q*, remain fixed during each cycle.

The detached fraction *r* can equivalently be interpreted as *r* = *P*(*detached*, *t*). Immediately after the transfer preceding the cycle we consider in our model, we have *r*_0_ = 1 because by definition all cells introduced into the reactor are carried across in the liquid in a detached state. There is then an interval of length Δ*t*_0_ until we reach the first dilution; during this period cells move from the initial *r*_0_ to a new value *r*_1_ through the process of attachment/detachment which we model as an exponential approach toward the steady-state value *q* given by:

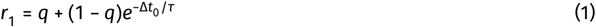

Here *τ* is a timescale for the dynamics of attachment/detachment defined by *τ* = 1/(*k_attach_* + *k_detach_*). This equation is used to give our system “memory”, i.e. allowing us to account for the biased impact of dilution/transfer on the detached and hence removable cell state.

We now consider each of the *n* total dilution events. The probability of a cell surviving the *i*th dilution, *S_i_*, is given by:

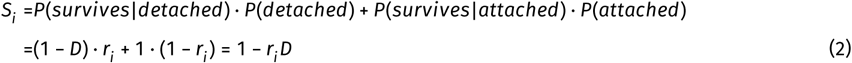

Here *D* is the dilution ratio defined as the fraction of liquid that is *removed* from the reactor during dilution (i.e. if *D* = 0.75 then 75% of the culture is removed and a detached cell has a 25% chance of surviving this). Typically for our experiment we had *D* ≈ 0.5. Because attached cells are not removed by dilution they are assigned a survival probability of 1. Immediately after dilution the new fraction of cells in the detached state is given by:

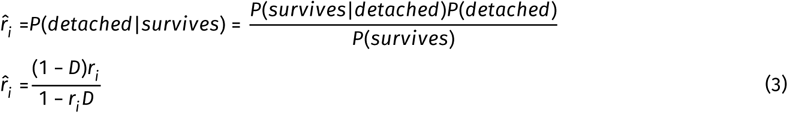

This is followed by an equilibration interval of Δ*t_D_* until the next dilution point during which the detached fraction re-balances according to:

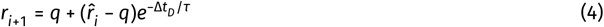

The above process repeats for *n* equally spaced dilutions with the same dilution factor, which brings the culture to its state immediately prior to transfer at the end of the cycle. At the time of transfer we have:

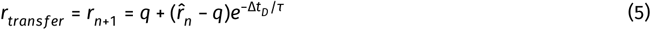

which means the probability of surviving transfer is:

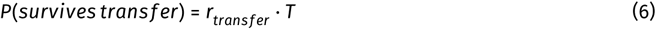

Here *T* is the fraction of the detached population transferred (e.g. *T* = 0.1 transfers 10% of detached cells to the next reactor); attached cells are left behind. Taken together the above probabilities give a (relative) fitness *W* for a lineage with exchange parameter *q* as:

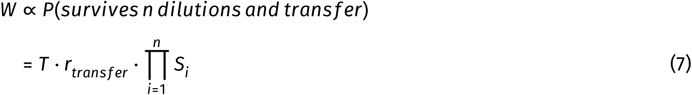

When growth rates are equal in the two states this recursion is exact for the linear attachment/detachment dynamics introduced below (27). This model can be simulated for varying *q* values (below), but it is worth first considering limiting cases. In particular, if attachment/detachment equilibrates quickly between events (i.e. *τ* ≪ Δ*t*_0_, Δ*t_D_*) then *r_i_* ≈ *q* at each dilution and hence:

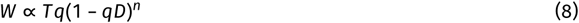

By taking the derivative of this function with respect to *q* we can identify the value *q*^∗^ which maximises fitness as

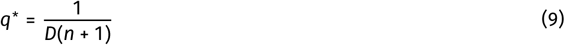

or *q*^∗^ = 1 if this exceeds 1. Note that *q*^∗^ is independent of the transferred fraction *T*. For the purposes of our experiment, minimising the selection for mutations that increase attachment corresponds to maximising *q*^∗^. A value of *q*^∗^ = 1 is possible (implying cells are always in liquid phase) and can be achieved most simply by performing only a single (*n* = 1) 50% dilution (*D* = 0.5) before each transfer. Fundamentally the reason our experiment did *not* do this is logistical; performing the transfer (and subsequent cleaning) routine is slow, costs media/cleaning reagents, and our hardware setup was not able to measure and dispense media quickly enough to achieve this. If we impose this limitation as a fixed time period between transfers of Δ*t_cycle_* ≈ Δ*t*_0_ +*n*Δ*t_D_* then to ensure a consistent population size we require:

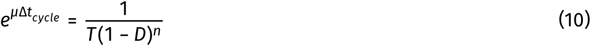

For a predominantly planktonic reference population, growth at rate *μ* balances removal by dilutions and transfer. One way to satisfy the above expression is to transfer a very small fraction of the population (i.e. small *T*) though this introduces undesirable population bottlenecks. Meanwhile, if our goal is to maximise the time between transfers while ensuring *q*^∗^ = 1 this is equivalent to minimising (1 − *D*)*^n^* subject to the constraint that *D* = 1/(1 + *n*) following from (9). This is achieved with:

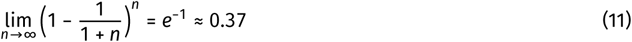

This model implies that we can do *slightly* better (i.e. achieve a larger time between transfers) than the *n* = 1, *D* = 0.5 single-dilution case above by *continually* diluting the culture (e.g. as in a standard turbidostat), though with only marginal gains. This was, however, again undesirable for logistical reasons: it requires constant use of valves and other hardware to deliver media into reactors (increasing wear and tear), and such an approach makes it difficult to perform real-time estimations of growth rate from OD data (i.e. it prevents fitting of exponential growth curves to the inter-dilution periods).

Returning to our full model in (7) we can extend this to include the impact of potentially unbalanced growth in the attached vs detached states. We start with approximate differential equations modelling the change in abundance of detached cells, *R*, and attached (or *bound*) cells, *B*, between two dilution events:

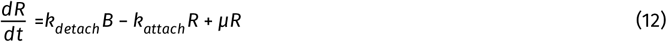

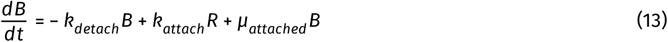

Given these equations, at any time the fraction of cells in the detached state is *r* = *R*/(*R* + *B*) into which the above can be substituted to find:

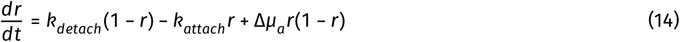

where Δ*μ_a_* = *μ* − *μ_attached_* is the reduction in growth rate while attached (the subscript *a* denotes the attached state). At equilibrium we have:

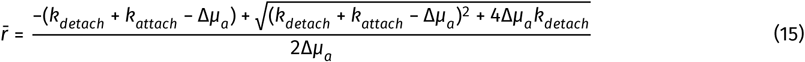

which reduces to *q* = *k_detac_*_ℎ_/(*k_attac_*_ℎ_ + *k_detac_*_ℎ_) as Δ*μ_a_* → 0, and confirms that a growth advantage in the detached state (Δ*μ_a_* > 0) pushes the equilibrium detached fraction *r̅* above *q*.

We now consider how this imbalance in growth rates impacts the overall fitness of a lineage across a full cycle of dilutions and transfer. We treat the transfer interval, Δ*t_cycle_*, as fixed by the protocol and the dilution timing as determined by the growth of the predominantly detached (planktonic) resident population. This is justified because we are interested in whether a *rare* mutant lineage with altered attachment behavior can invade a resident population that is predominantly planktonic: dilutions are triggered by the OD of the whole culture, which is dominated by the predominant existing phenotype, so a rare mutant experiences an event schedule that it does not itself influence. Under this assumption, *μ* sets the effective doubling time of the culture, and Δ*t_cycle_* is independent of the fraction of mutant cells in the attached state.

Over a cycle, detached and attached cells grow by factors *e^μ^*^Δ*t*^*^cycle^* and *e*^(*μ*−Δ*μ*^*^a^*^)Δ*t*^*^cycle^*, respectively. Their ratio is:

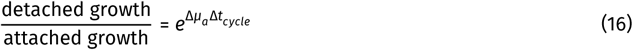

To incorporate this into our fitness expression, we note that a cell spends a fraction *q* of its time in the detached state and 1 − *q* in the attached state (under the fast equilibration approximation). The effective growth rate experienced by the lineage is therefore:

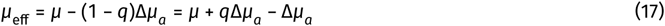

Since *μ* and Δ*μ_a_* are constants independent of *q*, only the term proportional to *q* contributes to differences in relative fitness between lineages. We can therefore write the growth contribution to fitness as:

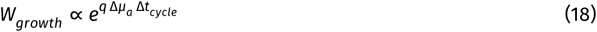

Combining this with the survival component derived previously (under the fast equilibration assumption), we obtain an updated expression for fitness:

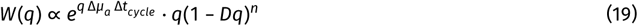

This expression is exact in the limit *τ* → 0: here *r*(*t*) = *q* at all times, so the lineage grows at the constant rate *μ* − (1 − *q*)Δ*μ_a_* and each dilution removes a fraction *qD* of it.

Setting *d* log *W*/*dq* = 0 in (19) gives the condition for the optimal strategy *q*^∗^:

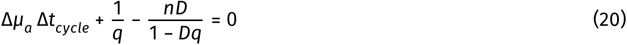

This expression generalises (9) by including the effect of differential growth. In the limit Δ*μ_a_* → 0 we recover the previous result. For Δ*μ_a_* > 0, the additional positive term biases the solution toward larger *q*, reflecting selection for increased time spent in the faster-growing detached state.

Using the growth–removal balance for detached cells, (10) gives:

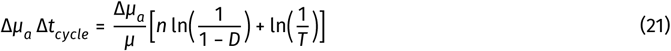

Substituting this into (20), we obtain an implicit equation for *q*^∗^:

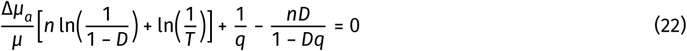

This form makes clear that the impact of growth differences scales with both the total growth per cycle (set by dilutions and transfer) and the relative growth disadvantage Δ*μ_a_*/*μ*. Note that in this formalization we treat Δ*μ_a_* as a reduction in the attached cell growth rate against a fixed detached growth rate. That is, setting Δ*μ_a_* = *μ* implies *μ_attacℎed_* = 0.

### Selective advantage of attachment and an invasion criterion

The optimal value *q*^∗^ identifies the highest-fitness attachment strategy for the specified parameters, but does not quantify how *strongly* attachment is selected. A more direct measure is the fitness of an attaching lineage relative to a lineage that never attaches (*q* = 1). From (19), per transfer cycle:

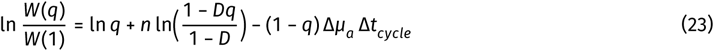

Consider a mutant that spends a small fraction *ε* of its time attached, i.e. *q* = 1 − *ε*. We define its per-cycle selection coefficient on a logarithmic scale as *s* = ln[*W*(1 − *ε*)/*W*(1)], so *s* > 0 means that attachment is favoured. Substituting *q* = 1 − *ε* into (23) and expanding to first order in *ε* gives:

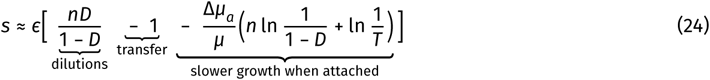

Each of the three terms has a direct interpretation. At a dilution the mutant retains a fraction 1−*D*+*Dε*, compared with 1 − *D* for a never-attaching lineage. Its relative survival is therefore 1 + *εD*/(1 − *D*), whose logarithm is approximately *εD*/(1 − *D*); summing over *n* dilutions gives the first term. Equivalently, *D*/(1 − *D*) = 1/(1 − *D*) − 1 is the excess survival advantage of attachment over the detached baseline. Transfer contributes ln(1 − *ε*) ≈ −*ε*, because only detached cells are carried over. Slower growth while attached contributes −*ε*Δ*μ_a_*Δ*t_cycle_*, with *μ*Δ*t_cycle_* given by the bracketed logarithmic term. Because (23) is concave in *q*, attachment is favored at all (*q*^∗^ < 1) if and only if the bracket in (24) is positive. This gives a critical growth penalty for attached cells:

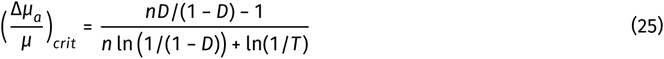

Below this value attachment is selected; above it, a never-attaching phenotype cannot be invaded by attaching mutants. For *D* = 1/2 the numerator is simply *n* − 1, so without a growth penalty attachment is favored whenever there is more than one in-reactor dilution per transfer. With *D* = 0.5 and *T* = 0.1, the 4 h protocol (*n* ≈ 9) gives (Δ*μ_a_*/*μ*)*_crit_* ≈ 0.94: attachment pays unless attached cells almost stop growing. The 2 h protocol (*n* ≈ 3) gives (Δ*μ_a_* /*μ*)*_crit_* ≈ 0.46: attachment is no longer selected if attached cells double more slowly than ∼37 minutes (compared with 20 minutes for detached cells). Shortening the transfer interval affects the terms of (24) unequally. It removes dilutions, which are the only source of benefit, while the transfer penalty stays fixed and the growth-penalty term shrinks less, because it retains the ln(1/*T*) contribution. We evaluate the magnitude of ln[*W*(*q*^∗^)/*W*(1)] for the full model and the actual experimental schedules below (Extended Data Fig. 12).

For *D* = 1/2, and noting that the logarithmic term in (24) equals *μ*Δ*t_cycle_*, the selection coefficient takes the compact form *s* ≈ *ε*(*n* − 1 − Δ*μ_a_* Δ*t_cycle_*).

### Cost of attachment

In addition to growing more slowly while attached, cells may pay a growth cost for producing and maintaining the machinery needed to attach (e.g. fimbriae), even while detached. If an attachment-conferring mutation reduces growth by Δ*μ_c_* in both states, this constitutive cost adds a term independent of *ε* (see (28) for the exact, non-perturbative form):

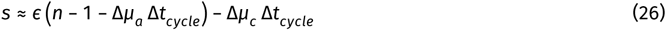

A costly attaching mutant is therefore favoured only if Δ*μ_c_* < *ε* (*n* − 1 − Δ*μ_a_* Δ*t_cycle_*)/Δ*t_cycle_*.

### Analysis

#### Numerical evaluation of the full model

To relax the fast-equilibration assumption without further approximation, we note that between events the model is the linear system for **x** = (*R*, *B*)^⍰^ given above, *d***x**/*dt* = *M***x**, so a full cycle can be written as an exact product of matrices:

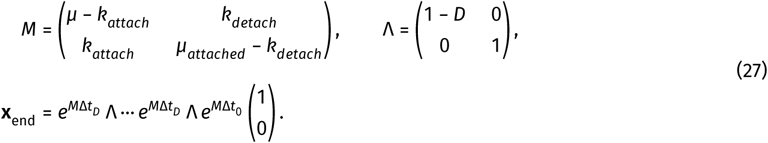

with *n* dilution matrices Λ, *k_detac_*_ℎ_ = *q*/*τ* and *k_attac_*_ℎ_ = (1 − *q*)/*τ*. The lineage fitness is then *W* = *T R*_end_ (only detached cells are transferred, and attached cells are removed when the reactor is sterilised). For Δ*μ_a_* = 0 this is identical to the recursion leading to (7), and for *τ* → 0 it reduces to (19). However, for Δ*μ_a_* ≠ 0 and finite *τ* it does not need the approximation in (18), which uses *q* in place of the time-averaged detached fraction. For OD-triggered schedules, the same product uses the intervals between successive events. Full-model results below use (27), evaluated with the closed-form 2 × 2 matrix exponential.

The effective exchange timescale *τ* is not measured directly. Experiments with *E. coli* show temporary surface attachments reversing within seconds to minutes [2], while firmer, fimbria-dependent attachment of MG1655 on polyethylene terephthalate (PET) surfaces can develop over approximately two hours [3]. These observations motivate considering both rapid exchange and slower dynamics comparable to the inter-dilution interval. With Δ*t_D_* ≈ 20 minutes, values of *τ*/Δ*t_D_* = 0.01–5 correspond to approximately 0.2–100 minutes, which we use as a broad exploratory range.

The growth penalty for attached cells, Δ*μ_a_*/*μ*, is similarly uncertain. Attached *Staphylococcus aureus* in rich batch culture grew exponentially at roughly half the planktonic rate, i.e. Δ*μ_a_* /*μ* ≈ 0.5 [4]. For *E. coli* MG1655 on PET surfaces in rich medium, the reported growth rates of attached and planktonic cells correspond to an attached-state growth penalty of roughly 58%, i.e. Δ*μ_a_* /*μ* ≈ 0.58 [5]. Surface-attached *E. coli* under flow also partition into dividing and growth-arrested subpopulations, with the arrested fraction, and hence the reduction in mean growth rate, increasing with flow rate [6]. These studies provide ballpark indications of possible growth penalties, rather than estimates for our reactors. We therefore explore Δ*μ_a_* /*μ* = 0–1, including moderate penalties of 0.25–0.5, to identify which values could explain the observed response to shortening the transfer interval.

We evaluate *q*^∗^ for representative parameter values *D* = 0.5 and *T* = 0.1 with the number of dilutions *n* varied from 1 to 10 (Extended Data Fig. 11). Panel A shows *q*^∗^ under the fast-equilibration approximation (i.e. *τ* ≪ Δ*t_D_*), obtained by solving (20) for several values of Δ*μ_a_*/*μ* ranging from 0 (no growth reduction for attached cells) to 1 (zero growth for attached cells). As expected, when Δ*μ_a_* = 0 the solution recovers *q*^∗^ = 1/[*D*(*n* + 1)] from (9), and increasing Δ*μ_a_* /*μ* shifts *q*^∗^ upward, reflecting the additional selective advantage of spending time in the faster-growing detached state. We then relax the fast-equilibration assumption by evaluating (27) across attachment/detachment timescales *τ*/Δ*t_D_* from 0.01 (near-instantaneous equilibration) to 5.0 (slow equilibration), for Δ*μ_a_*/*μ* = 0, 0.25 and 0.5 (Extended Data Fig. 11B,C,D). At small *τ*/Δ*t_D_* the full model converges to the analytic prediction in all cases. For Δ*μ_a_* = 0 (Extended Data Fig. 11B), slower equilibration always increases *q*^∗^. Cells transferred into a fresh reactor start fully detached, and with slow exchange they remain mostly detached through the early dilutions. Here the analytic result 1/[*D*(*n* + 1)] is a strict lower bound. With a growth penalty (Extended Data Fig. 11C,D), intermediate timescales (0.25 ≲ *τ*/Δ*t_D_* ≲ 1) shift *q*^∗^ slightly *below* the fast-equilibration value (e.g. *q*^∗^ = 0.48 versus 0.53 for *n* = 9, Δ*μ_a_*/*μ* = 0.5, *τ*/Δ*t_D_* = 1). This is because the period spent fully detached after each transfer partly offsets the growth cost of a given *q*. With slow exchange (*τ*/Δ*t_D_* = 5), *q*^∗^ is increased in all cases. The fast-equilibration results are therefore not a strict lower bound when Δ*μ_a_* > 0. However, they lie within ∼0.06 of the full model for *τ*/Δ*t_D_* ≤ 1 and become conservative (underestimating *q*\*) for slower exchange.

**Extended Data Figure 11.**
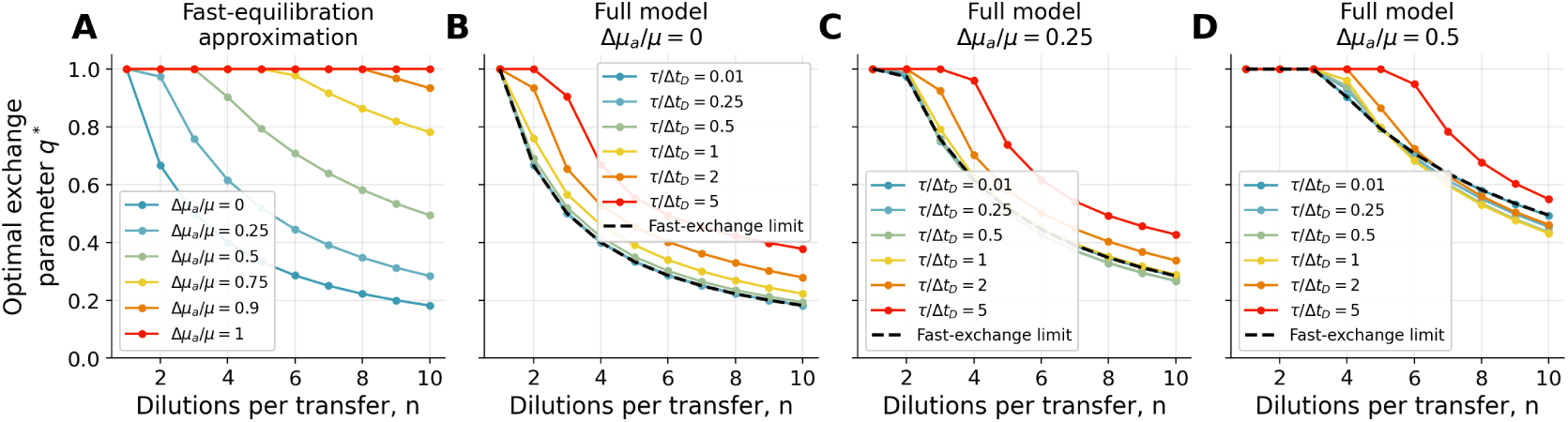
Optimal exchange parameter q^∗^ for lineage fitness W(q), with D = 0.5, T = 0.1. Here *q* = *k_detac_*_ℎ_ /(*k_attac_*_ℎ_ + *k_detac_*_ℎ_) is the equilibrium detached fraction for equal growth rates; the actual detached fraction can differ from q. **A:** Fast-equilibration approximation, (20). **B,C,D:** Full dynamic model, (27), for Δ*μ_a_*/*μ* = 0 (B), 0.25 (C) and 0.5 (D), at the attachment/detachment timescales *τ*/Δ*t_D_* shown; dashed lines show the fast-equilibration result. In the fast-exchange limit and without a growth penalty, attachment is favoured (*q*^∗^ < 1) for any *n* ≥ 2. With Δ*μ_a_*/*μ* = 0.5 (40-minute doubling time for attached cells versus 20 minutes for detached cells), *q*^∗^ = 1 for all *n* ≤ 3 and all *τ*. With Δ*μ_a_*/*μ* = 0.25 (∼27-minute doubling time), *q*^∗^ ≥ 0.97 for *n* ≤ 2, but at *n* = 3 *q*^∗^ falls to 0.75–0.93 unless exchange is slow (*τ*/Δ*t_D_* ≳ 5).

#### Selective advantage of attachment under the 4 h and 2 h protocols

The optimal phenotypes above maximise fitness for the specified parameters; the strength of selection for attachment is quantified by the fitness advantage of the best attaching phenotype over a never-attaching one, ln[*W*(*q*^∗^)/*W*(1)] (23). We express this logarithmic fitness advantage per transfer cycle, spanning 4 h or 2 h according to the protocol. The result is shown in Extended Data Fig. 12. In the fast-equilibration limit (Extended Data Fig. 12A) and without a growth penalty, the advantage grows almost linearly with the number of dilutions per cycle: it is ≈ 3.68 per cycle at *n* = 9 but only ≈ 0.52 at *n* = 3. With a growth penalty of Δ*μ_a_*/*μ* = 0.5, attachment is still favoured at *n* = 9 (≈ 0.8 per cycle) but not at *n* ≤ 3. Extended Data Fig. 12B shows the critical growth penalty, (25), together with its full-model counterpart (the smallest Δ*μ_a_*/*μ* for which no attaching phenotype at the given *τ* outperforms *q* = 1). The full-model critical penalty always lies at or below the analytic value, so (25) is a conservative (upper) bound on the growth penalty needed to suppress attachment. Slow exchange lowers it substantially: at *n* = 3 it falls from 0.46 (fast exchange) to 0.39 at *τ*/Δ*t_D_* = 1 and 0.06 at *τ*/Δ*t_D_* = 5, whereas at *n* = 9 it remains above 0.7 for all *τ* considered.

Extended Data Fig. 12C,D shows the full model on the event schedules generated by the two experimental protocols, i.e. the dilution times produced by a never-attaching resident population under the OD-triggered protocol (minimum inter-dilution period 0.33 h), averaged over 35 transfer cycles. These alternate between 8 and 9 dilutions per cycle under the 4 h protocol (mean 8.7), and between 2 and 3 under the 2 h protocol (mean 2.7). Under the 4 h protocol, the best attaching phenotype has an advantage of 2.53–3.50 per cycle without a growth penalty, 1.24–1.95 for Δ*μ_a_*/*μ* = 0.25 and 0.29–0.75 for Δ*μ_a_*/*μ* = 0.5. The advantage only vanishes for Δ*μ_a_*/*μ* ≳ 0.70–0.93 (depending on *τ*), i.e. when attached cells double more slowly than ∼67–290 minutes. Under the 2 h protocol, the advantage is at most 0.40 per cycle (for Δ*μ_a_* = 0 and fast exchange) and ≤ 0.06 per cycle for Δ*μ_a_*/*μ* = 0.25. It vanishes entirely for Δ*μ_a_*/*μ* ≳ 0.43 for every *τ*, and for any growth penalty when exchange is slow (*τ*/Δ*t_D_* = 5).

**Extended Data Figure 12.**
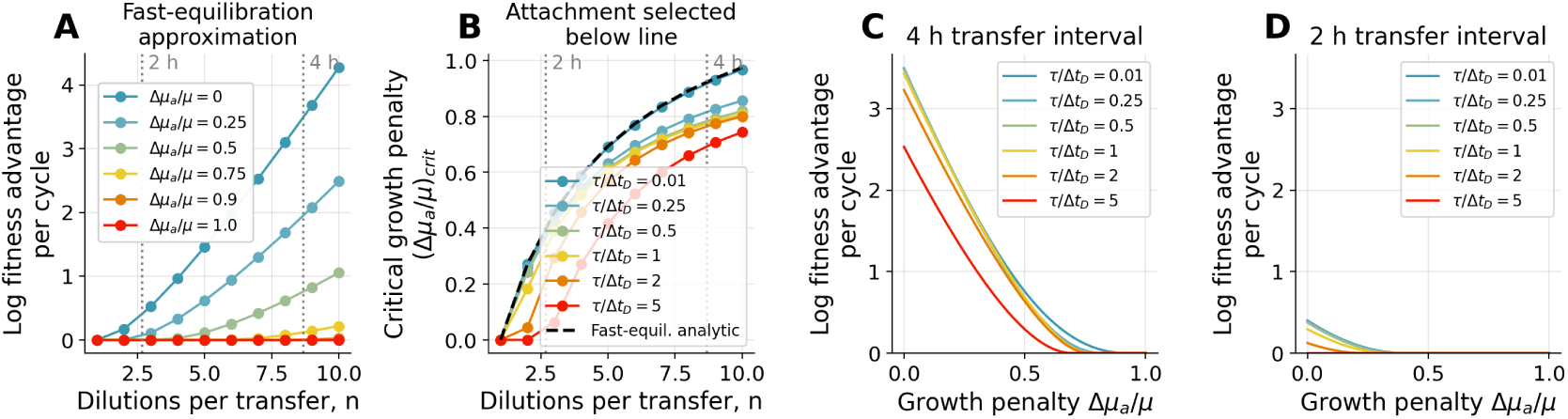
Strength of selection for attachment, with *D* = 0.5, *T* = 0.1. **A:** Per-cycle log fitness advantage of the optimal attaching phenotype over a never-attaching phenotype, ln[*W*(*q*∗)/*W*(1)], in the fast-equilibration limit (23), as a function of the number of dilutions per transfer *n*. Dotted lines mark the mean number of dilutions per cycle in the 2 h and 4 h protocols. **B:** Critical attached-state growth penalty below which attachment is selected: analytic fast-equilibration result (25) (dashed) and full model (27) for the indicated τ/Δ*t_D_*. **C,D:** Per-cycle log fitness advantage of attachment in the full model, evaluated on the event schedules of the 4 h (C) and 2 h (D) protocols (minimum inter-dilution period 0.33 h, detached-cell doubling time 20 min), as a function of Δ*μ_a_*/*μ*.

Because *q* = 1 is always available, ln[*W*(*q*^∗^)/*W*(1)] cannot be negative, and so does not show how strongly attachment is opposed once it is disfavored. Extended Data Fig. 13 therefore shows the selection gradient at *q* = 1, *σ* = −*∂* ln *W*/*∂q* | _*q*=1_, expressed per cycle. This is *s*/*ε* for a mutant with exchange parameter *q* = 1 − *ε* in the limit *ε* → 0 (the bracket in (24) for fast exchange). Its zero crossings coincide with the critical penalties above. Under the 4 h protocol (Extended Data Fig. 13A), the gradient is positive for Δ*μ_a_*/*μ* ≲ 0.70–0.93 and large at small Δ*μ_a_* (7.7–28.4 per cycle for Δ*μ_a_* = 0). Under the 2 h protocol (Extended Data Fig. 13B), it becomes negative for Δ*μ_a_*/*μ* ≳ 0.25–0.43, and for slow exchange is negative at all Δ*μ_a_*; rare attaching mutants are then selected against (e.g. a gradient of approximately −0.40 to −0.71 per cycle at Δ*μ_a_*/*μ* = 0.5). The large values at 4 h for slow exchange arise because attached cells escape dilution and return to the liquid slowly, amplifying the effect of a small change in *q* over successive dilutions.

**Extended Data Figure 13.**
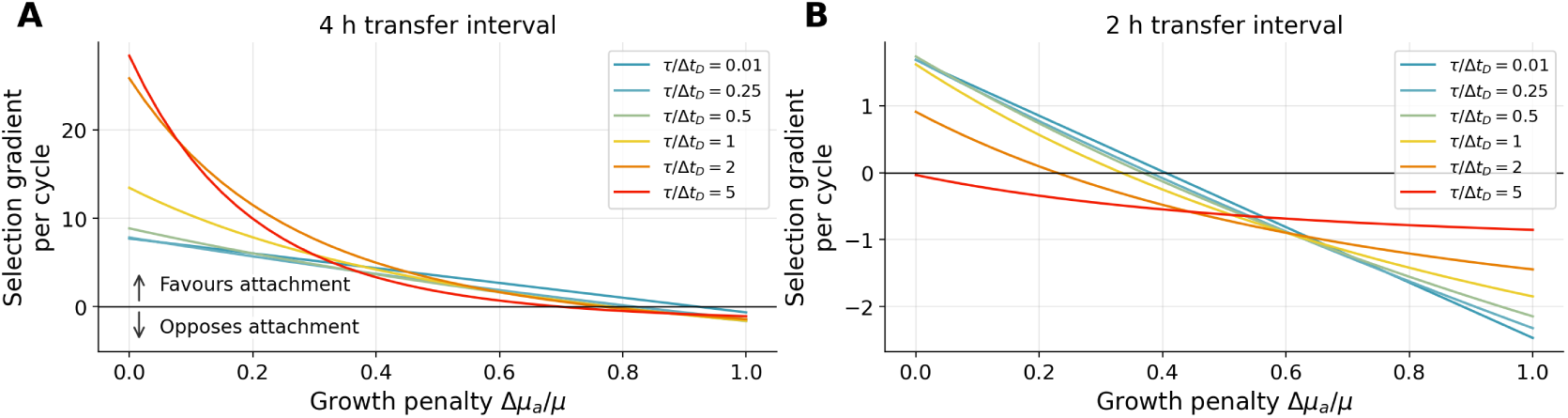
Selection gradient on attachment at *q* = 1, with *D* = 0.5, *T* = 0.1. Positive values indicate that rare attaching mutants invade a never-attaching population; negative values indicate selection against attachment. **A,B:** Full model, (27), on the event schedules of the 4 h (A) and 2 h (B) protocols, for the indicated τ/Δ*t_D_*. The gradient is expressed per cycle; note the different vertical scales. Arrows in A indicate the direction of selection above and below zero.

#### Cost budget for attachment and selection on planktonic growth

Experimentally, the 4 h protocol coincided with a decline in planktonic growth rate (Fig. 1G). In the fast-exchange limit, consider a change in detached-cell growth rate while holding *q*, the attached-cell growth rate and the resident event schedule fixed. The lineage’s effective growth rate is *qμ* + (1 − *q*)*μ_attached_*, giving *∂* ln *W*/*∂μ* = *q* Δ*t_cycle_*. Attachment therefore weakens, but does not reverse, selection for faster detached-cell growth. A decline in planktonic growth rate driven by selection for attachment thus requires attachment-conferring mutations to carry a growth cost (e.g. through fimbrial expression), with the benefit of attachment outweighing that cost. Rather than assume a form for this trade-off, we ask how large such a cost can be while attachment remains favoured. For a variant whose growth rate is reduced by Δ*μ_c_* in both states, *M* → *M* − Δ*μ_c_I* in (27), which multiplies *R*_end_ by 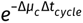 and leaves *q*^∗^ unchanged. Its fitness relative to a cost-free, never-attaching lineage is therefore exactly ln[*W*(*q*^∗^)/*W*(1)] − Δ*μ_c_* Δ*t_cycle_*, and attachment is favoured provided:

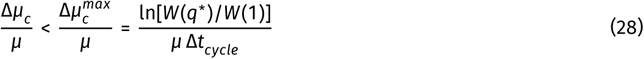

i.e. the per-cycle log fitness advantage in Extended Data Fig. 12C,D divided by *μ*Δ*t_cycle_*. A uniform cost is the most stringent case; a cost incurred only by detached cells would be tolerated up to a larger value.

Under the 4 h protocol (Extended Data Fig. 14A), 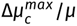 is 30–42% for Δ*μ_a_* = 0, 15–24% for Δ*μ_a_*/*μ* = 0.25 and 3–9% for Δ*μ_a_* /*μ* = 0.5, reaching zero only for Δ*μ_a_* /*μ* ≳ 0.70–0.93. Attachment mutations that substantially slow planktonic growth can therefore be favoured, so a decline in growth rate might arise whenever such (costly) mutations are available. Under the 2 h protocol (Extended Data Fig. 14B), 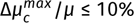 for Δ*μ_a_* = 0, ≤ 1.4% for Δ*μ_a_*/*μ* = 0.25, and zero for Δ*μ_a_* /*μ* ≳ 0.43 or slow exchange. The 2 h protocol therefore tolerates much smaller adhesion costs, while reversions removing costly adhesion (e.g. *fimS* switching Off, Fig. 1E) are favoured both through faster growth and through reduced attachment.

Across lineages, planktonic exponential growth slowed by approximately 5% during the 4 h phase (Fig. 1G). If this decline reflects an adhesion-associated growth cost, it indicates that the 4 h protocol tolerated a cost at least of this order. The observed reduction does not identify the maximum tolerable cost or imply that the populations had reached an evolutionary endpoint. Taking Δ*μ_c_*/*μ* = 0.05 as a benchmark uniform cost in (28), the 2 h protocol cannot support this cost for any *q* across the exchange timescales examined once Δ*μ_a_*/*μ* ≳ 0.12 (Extended Data Fig. 14B). Numerically, the upper envelope crosses the 5% benchmark at Δ*μ_a_*/*μ* ≈ 0.115, and the maximum tolerable cost is approximately 4.8% at Δ*μ_a_* /*μ* = 0.12. Thus, even a modest attached-state growth penalty could make adhesion carrying a cost of the observed magnitude uncompetitive under the 2 h protocol, although attachment with a smaller cost and little attached-state growth penalty could still be favoured.

**Extended Data Figure 14.**
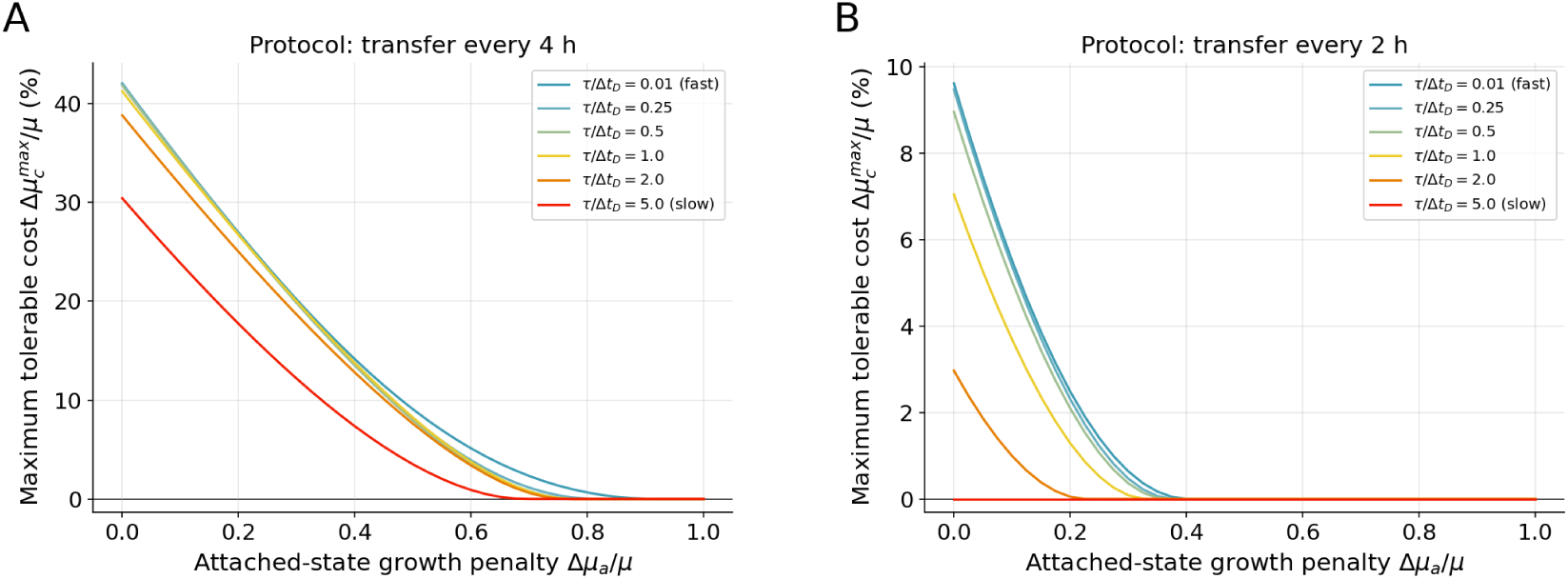
Maximum growth cost that attachment can carry (28), for the 4 h (A) and 2 h (B) protocols, as a function of the attached-state growth penalty Δ*μ_a_*/*μ* and exchange timescale *τ*/Δ*t_D_*. *D* = 0.5, *T* = 0.1, minimum inter-dilution period 0.33 h, detached-cell doubling time 20 min. Note the different vertical scales.

These bounds apply to rare variants in a predominantly planktonic population. As attaching variants spread, attached biomass increasingly drives the OD-triggered dilutions, which then occur at the maximum permitted rate (Extended Data Fig. 15). This increases the effective *n* and further penalises planktonic cells, raising the advantage of attachment and hence 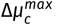. This positive feedback is not included above, making these estimates conservative for the 4 h protocol.

#### Dynamic simulations

We additionally simulated the explicit population dynamics of detached (*R*) and attached (*B*) cell states over multiple transfer cycles. Between events (dilutions and transfers), *R*(*t*) and *B*(*t*) were propagated exactly using the closed-form solution of the linear system in (27), including both growth and attachment/detachment fluxes. Dilutions (which multiply the detached population by 1 − *D* and do not affect the attached population) were triggered when the total measured density *R* + *B* reached a threshold of 1.0 (normalized units). Dilutions were subject to a minimum time gap between successive dilutions, and were not performed within half of this gap before a scheduled transfer. Transfers occurred on a fixed timer (either every 2 h or 4 h), at which point a fraction *T* of the detached population was carried to the new reactor and all attached cells were removed. These rules follow the dilution/transfer protocols implemented on the machine. Threshold crossings were located by scanning forward from the earliest permitted dilution time and refining with Brent’s method. Cells are assumed to have a doubling time in the detached state of 20 minutes. No additional free parameters were introduced.

Each simulation was run at the exchange parameter *q*^∗^ that maximises lineage fitness, (27), for the given Δ*μ_a_*/*μ* and *τ*/Δ*t_D_*, evaluated on the same resident event schedules as Extended Data Fig. 12C,D. Whereas the preceding invasion calculations place rare mutants on a prescribed planktonic-resident schedule, these simulations assign the chosen *q*^∗^ to the whole population and allow its biomass to determine the dilution times. They illustrate density feedback when a phenotype favoured on the resident schedule is common. The chosen *q*^∗^ need not remain optimal on this altered schedule, and these simulations do not establish an evolutionary endpoint or a strict worst-case bound. Each simulation starts from a purely detached population at density *T* and runs for 12 h.

As we do not have direct measurements of Δ*μ_a_* and *τ*, Extended Data Fig. 15 illustrates simulations across a range of *τ*/Δ*t_D_* and Δ*μ_a_*/*μ* values for the initial 4.0 h inter-transfer interval, which we found to select strongly for biofilm formation. The panels span attached-state growth penalties Δ*μ_a_*/*μ* = 0.4, 0.5, 0.6 and 0.8. For penalties of 0.4–0.6, the selected phenotypes attach substantially (*q*^∗^ ≈ 0.40–0.77), and the reactor loses control of total density. Once the threshold is first reached, a large share of the biomass is attached and therefore unaffected by dilution, so even dilutions at the maximum permitted rate cannot return the measured density to the threshold. The total then overshoots, and increasingly so in later cycles when Δ*μ_a_*/*μ* ≤ 0.5. The form of this loss of control depends on the exchange timescale. For fast or intermediate exchange (*τ*/Δ*t_D_* ≤ 1) the two states remain close to their equilibrium ratio, and attached and detached populations grow together. Every simulation starts with all cells detached after transfer. For slow exchange (*τ*/Δ*t_D_* = 5), attachment and detachment both occur over several inter-dilution intervals, so the attached population builds gradually through attachment and subsequent growth. Slow return to the liquid allows attached cells to accumulate across dilutions and, when attachment is favored, to contribute strongly to the measured density late in the cycle. This produces a characteristic within-cycle rise in total density, qualitatively similar to the biofilm-associated OD traces in Fig. 1C. Larger growth penalties reduce the overshoot, but even at Δ*μ_a_*/*μ* = 0.6 the total exceeds the threshold during each cycle. At Δ*μ_a_*/*μ* = 0.8, attachment is weak for fast exchange (*q*^∗^ ≈ 0.90 at *τ*/Δ*t_D_* = 0.05) and absent at the other exchange timescales shown (*q*^∗^ = 1); the attachment-associated loss of density control largely disappears.

**Extended Data Figure 15.**
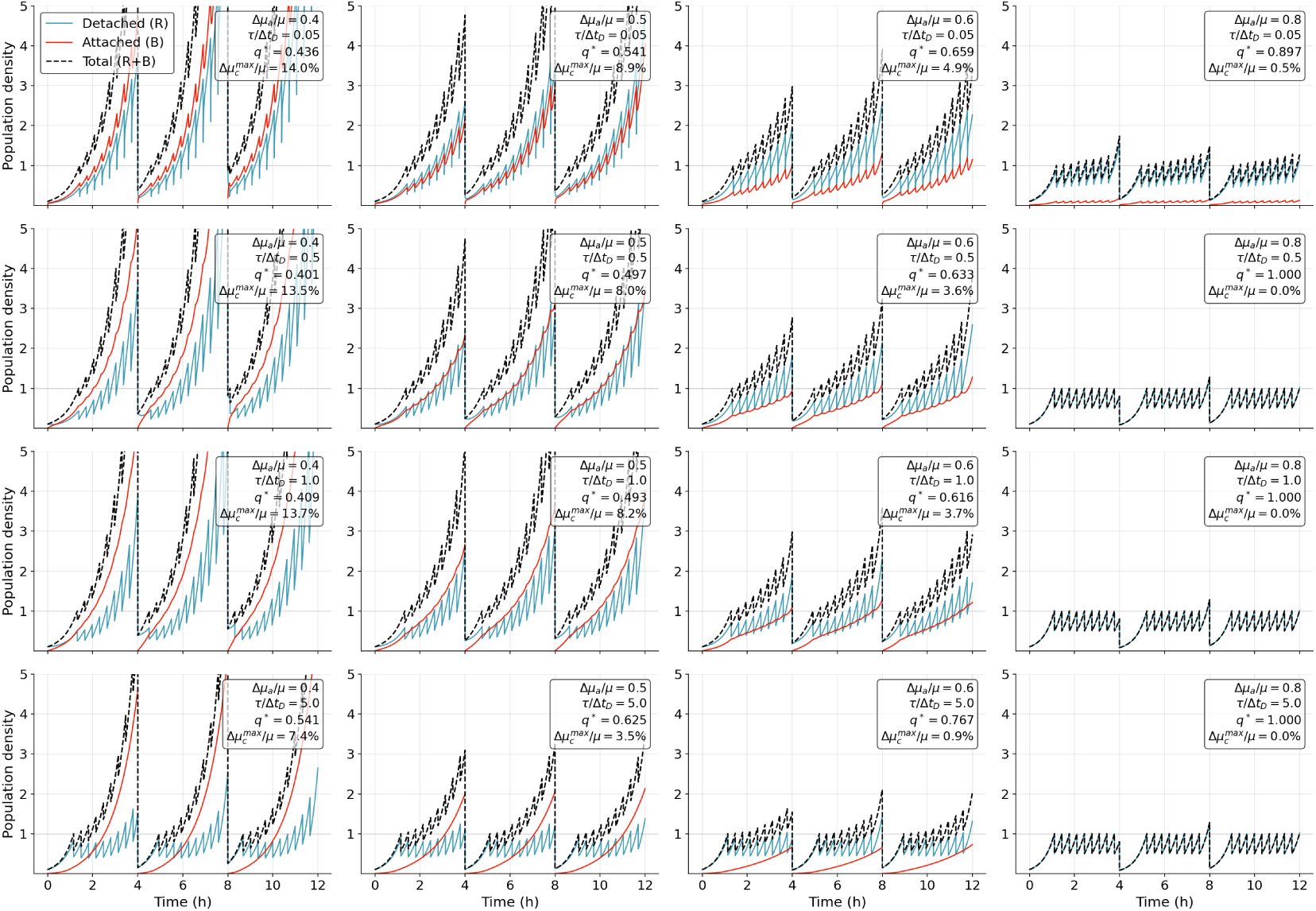
Population dynamics simulations, 4 h transfer interval. Here *D* = 0.5, *T* = 0.1, transfer every 4.0 h, minimum inter-dilution period 0.33 h, detached-cell doubling time 20 min. The resident schedule has 8–9 dilutions per cycle (mean 8.7). Each panel uses the *q*^∗^ that maximises lineage fitness on this schedule for the indicated Δ*µ*_a_/*µ* (columns) and *τ*/Δ*t*_D_ (rows); boxes also give Δµ*_c_^max^*/*µ*, the largest uniform growth cost this phenotype could carry while remaining favoured over a cost-free, never-attaching lineage (28). The vertical axis is linear. This parameter set corresponds to the automation protocol used prior to 19,000 generations, during which biofilm formation was observed to be selected for. Note that the direct sum *R* + *B* used as the total density (which triggers dilution) treats detached and attached cells as contributing equally to the *measured* optical-density used to trigger dilutions in experiments; this is *approximately* anticipated (e.g. within a factor of 2) for our experimental setup based on estimations of the relative surface area/volumes that cells inhabit in each state.

In Figs. 15 and 17 the minimum inter-dilution time is 20 minutes, matching the doubling time of detached cells. Extended Data Fig. 16 reduces this to 15 minutes, which allows dilutions to occur faster than the detached population can regrow whenever attached cells hold the measured density above threshold. This limits the overshoot at Δ*μ_a_*/*μ* = 0.5 and restores approximate control at Δ*μ_a_*/*μ* = 0.6, while pronounced overshoot persists at Δ*μ_a_*/*μ* = 0.4. The improved control can depress the detached population: at Δ*μ_a_*/*μ* = 0.6, it ends the final cycle at approximately 0.4–0.8 of the threshold, strengthening the bottleneck at transfer. At Δ*μ_a_*/*μ* = 0.8, attachment is again weak or absent.

**Extended Data Figure 16.**
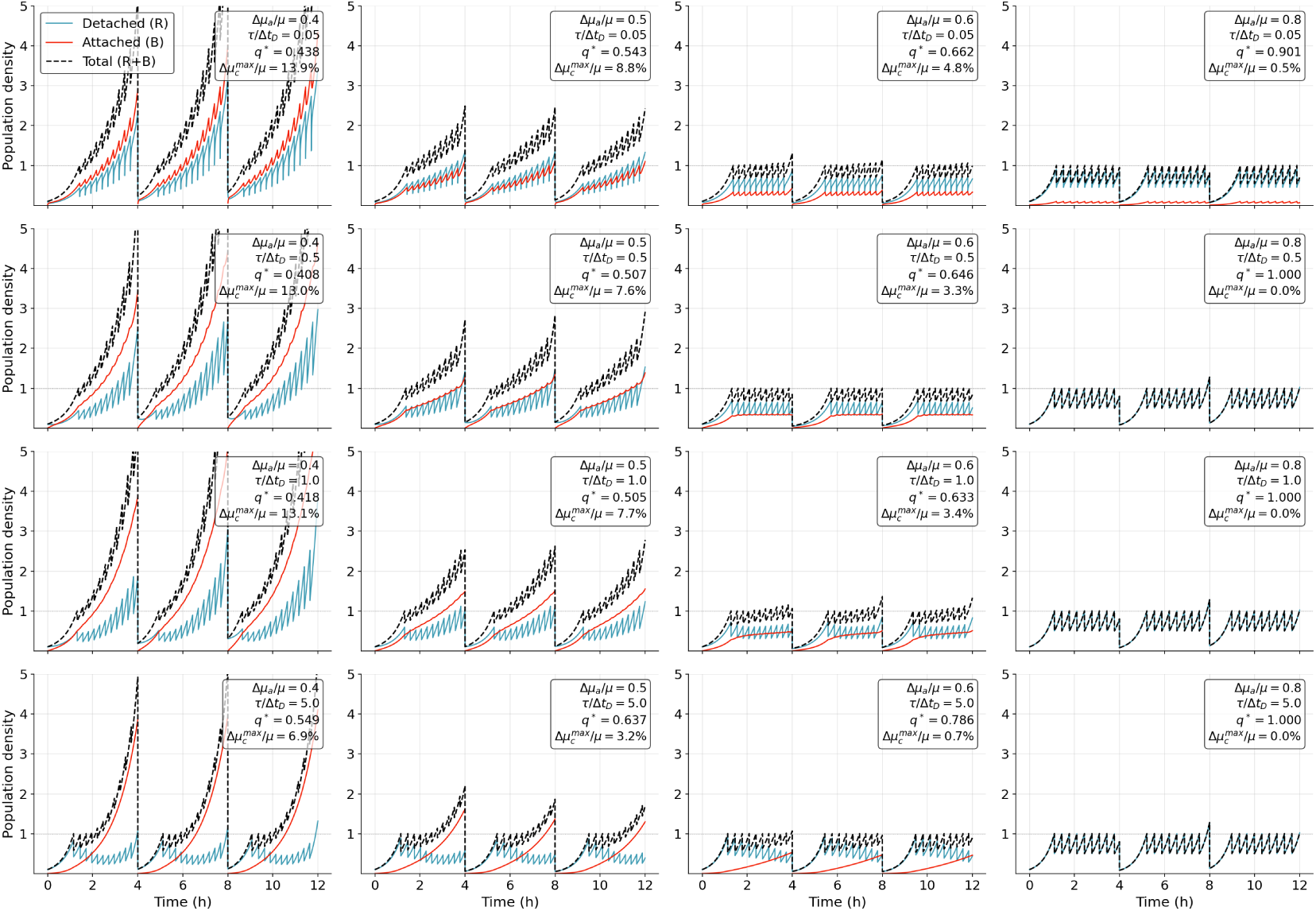
Population dynamics simulations, 4 h transfer interval with a shorter minimum inter-dilution period. As Extended Data Fig. 15 but with a minimum inter-dilution period of 0.25 h, shorter than the detached-cell doubling time (20 min); the resident schedule again has 8–9 dilutions per cycle. When attached cells hold the measured density above threshold, the detached population is now diluted faster than it can regrow. This restores approximate control of total density for larger growth penalties, at the cost of a smaller detached population and hence a stronger bottleneck at transfer.

Finally, in Extended Data Fig. 17 the inter-transfer time is reduced to 2 hours, reducing the number of dilutions per cycle to 2–3. A never-attaching phenotype is then optimal (*q*^∗^ = 1) for Δ*μ_a_*/*μ* = 0.5 at every *τ*, and for slow exchange (*τ*/Δ*t_D_* = 5) at every growth penalty shown, including Δ*μ_a_* = 0. For Δ*μ_a_*/*μ* = 0.3 the optimal phenotypes attach only weakly (*q*^∗^ ≈ 0.88–0.95), the attached population remains below ∼20% of the threshold, and dilution control is maintained. Substantial attachment, and a visible overshoot of total density, occurs only when attached cells grow almost as fast as detached cells (Δ*μ_a_* /*μ* ≲ 0.15) and exchange is not slow. Attached cells would therefore produce little disruption of OD control under the 2 h protocol unless their doubling time were close to that of detached cells (here, ≲24 minutes versus 20 minutes, corresponding to Δ*μ_a_* /*μ* ≲ 0.15). Whether attached cells achieve such growth rates in our reactors remains unknown. Prior selection for attachment could favor faster growth in the attached state, potentially allowing attachment to persist after transfer intervals are shortened. Populations with different evolutionary histories could therefore respond differently to the same protocol change. This raises the possibility of evolutionary hysteresis: attachment optimised under a more permissive protocol might persist under conditions that select against its initial establishment.

**Extended Data Figure 17.**
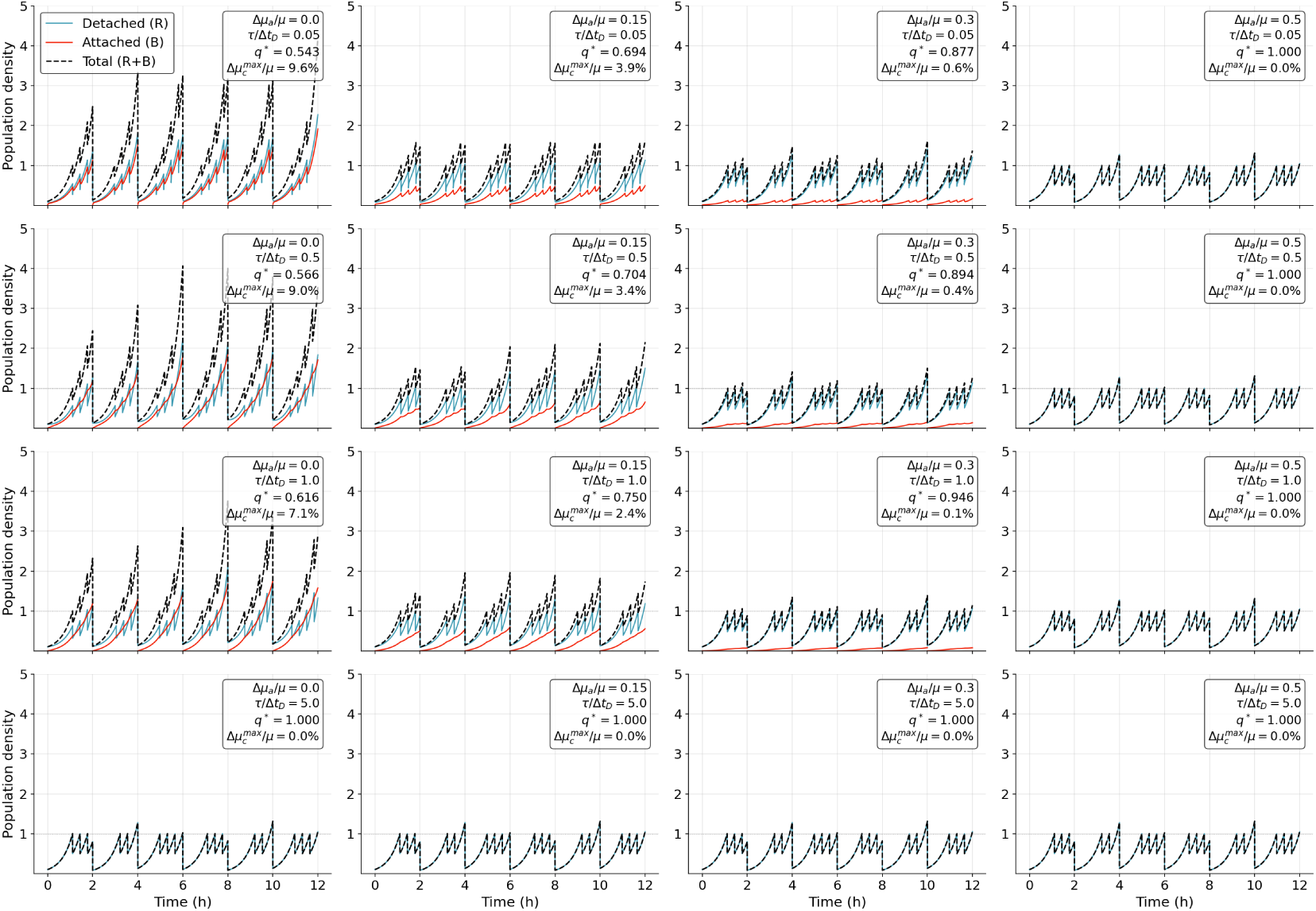
Population dynamics simulations, 2 h transfer interval. Here D = 0.5, *T* = 0.1, transfer every 2.0 h, minimum inter-dilution period 0.33 h, detached-cell doubling time 20 min. The resident schedule has 2–3 dilutions per cycle (mean 2.7). Panels are annotated as in Extended Data Fig. 15. Note the lower range of Δ*µ_a_*/*µ* (columns) compared with Extended Data Figs. 15 and 16. This parameter set corresponds to the automation protocol used after 19,000 generations, during which biofilm formation was not observed.

#### Changing growth rates

The calculations above focus on the protocol change near 19,000 generations, when planktonic doubling times were approximately 20 minutes. Subsequent evolution towards doubling times of approximately 16 minutes by 60,000 generations increases the number of dilutions within the same 2 h transfer interval. We therefore recalculated the invasion frontier in (28) for doubling times of 20, 18, 16 and 14 minutes, keeping *D*, *T* and the dilution rules fixed (Extended Data Fig. 18). The mean number of dilutions per cycle rises from 2.7 at 20 minutes to 4.2 at 16 minutes and 5.3 at 14 minutes. For fast exchange, a 5% machinery cost can be tolerated up to an additional attached-state growth penalty of approximately 12% at a 20-minute doubling time, but 31% at 16 minutes. Faster planktonic growth can therefore widen the range of costly adhesion phenotypes that are able to invade; the earlier 12% threshold is specific to the 20-minute growth rate at the time of protocol change, rather than a fixed long-term bound.

**Extended Data Figure 18.**
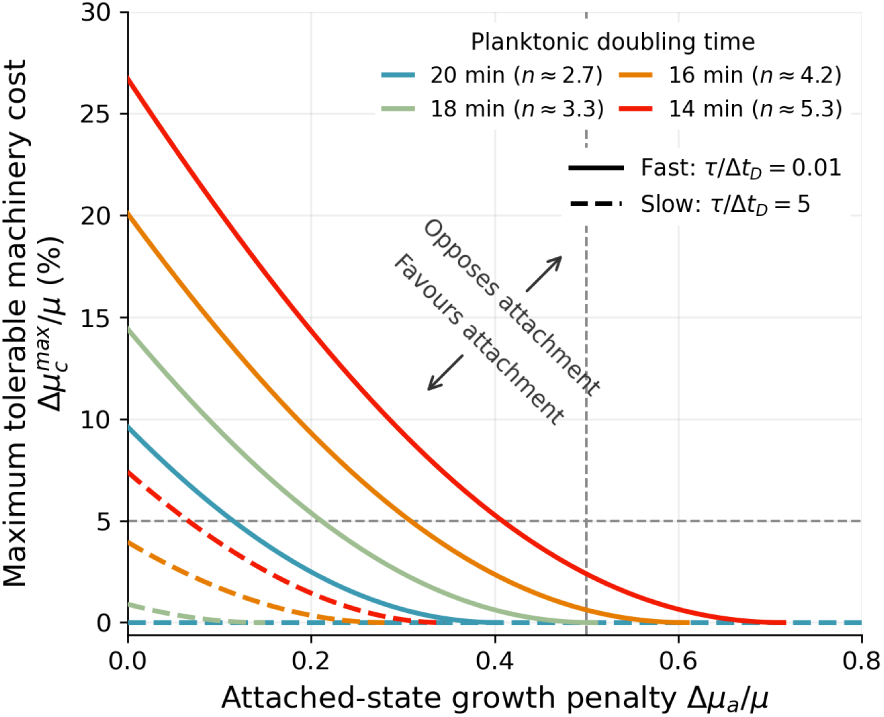
Faster growth expands the adhesion invasion frontier under 2 h transfers. Colours indicate planktonic doubling times. Solid and dashed curves show *τ*/Δ*t_D_* = 0.01 and 5 (i.e. best and worst cases for attachment rate), with Δ*t*_D_ = ln 2/*μ* at each growth rate. Here *D* = 0.5, *T* = 0.1 and the minimum inter-dilution gap remains 0.33 h. Attachment phenotypes below each curve (e.g. with requisite small cost/growth penalty) have positive invasion fitness, while above it they are selected against. The horizontal grey dashed line represents the observed 5% adhesion machinery cost, and the vertical the literature-estimated 50% growth penalisation in attached state.

#### Summary and limitations

Taken together, halving the transfer interval reduced the per-cycle log fitness advantage of attachment more than eightfold even in the most favorable case for attachment (Δ*μ_a_* = 0). For attached-state growth penalties between Δ*μ_a_*/*μ* ≈ 0.43 and 0.70, the model predicts a change in the sign of selection at every exchange timescale examined, from favouring attachment under the 4h protocol to disfavouring it under the 2h protocol. Literature estimates of the attached-state growth penalty are of order Δ*μ_a_*/*μ* ≈ 0.5 [4, 5]. At this level, attachment is not selected under the 2h protocol at any exchange timescale examined, including near-instantaneous exchange, even without a constitutive cost (Δ*μ_c_* = 0), whereas under the 4h protocol it remains favoured and can carry a constitutive cost of approximately 3–9% of *μ*, bracketing the ∼5% slowing of planktonic growth observed during the 4h phase. More generally, halving the interval reduced the constitutive cost that attachment can carry from tens of percent of *μ* to at most ∼10%, consistent with the decline and subsequent recovery of growth rate either side of the protocol change (Fig. 1G). An adhesion phenotype paying a uniform 5% cost is uncompetitive under the 2h protocol once its additional attached-state growth penalty exceeds approximately 12% of *μ*, across the exchange timescales examined (Extended Data Fig. 14B). Weak residual selection for attachment under the 2h protocol is predicted only if attached cells grow at near-planktonic rates, consistent with the possibility that intermediate adhesion may remain beneficial after the protocol change. The existence of a favourable, low-cost attachment phenotype does not imply that it is readily accessible from a predominantly planktonic population. If acquiring adhesion initially incurs costs above the invasion threshold, selection against these early variants would restrict opportunities for subsequent reductions in adhesion cost or improvements in attached-cell growth. The 2-hour protocol could therefore impede the stepwise evolution of efficient attachment, even where such a phenotype would be favoured once achieved. These results identify conditions under which shortening the transfer interval could suppress selection for attachment, consistent with the observed disappearance of biofilms and reversal of *fimS* orientation after the protocol change at 19,000 generations (Fig. 1C,E).

The model has several limitations. It treats attachment as a single two-state process with constant rates. It also does not explicitly distinguish detachment of attached cells from release of planktonic daughters during division, as observed in *E. coli* [7]. Such release could allow attached cells to remain protected during dilution while contributing transferable descendants; distinguishing these processes is a direction for future work. The model also ignores limits on wall area and any associated influence of attached population size on its growth rate. Costs of adhesion machinery paid by all cells regardless of state are treated only through the bound in (28), rather than through an explicit trade-off. The fitness and cost-budget calculations describe rare variants in a predominantly planktonic population. The population simulations instead illustrate density feedback when a phenotype favored on that resident schedule is common; they do not model its evolutionary trajectory.

## Supplementary Note 3 - Metagenomics processing pipeline

The output from Illumina sequencing was first processed using Breseq (v0.39.0) [8]. For each sample, the variants were called using the following command:

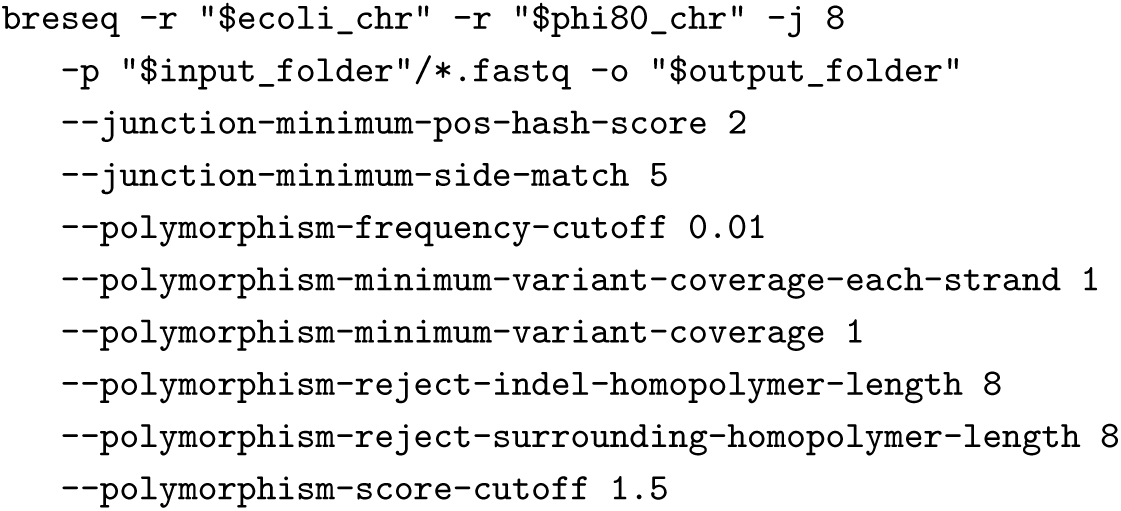

where “ecoli_chr” and “phi80_chr” designate the filepaths for the reference genomes from *E. coli* MG1655 (RefSeq U00096.3) and the Φ80 phage [9] (RefSeq JX871397). Variants that were already detected in the ancestor (VH1000), corresponding to the differences between VH1000 and MG1655 as well as some common sequencing artifacts, were removed from all samples.

In early timepoints (2,500 generations), a few variants were present in all 8 lineages at an intermediate frequency. While several of these variants later went extinct, a few of them eventually rose to fixation. This is notably the case for *rpoS*(Y283D) (fixed in all populations except C) and *rpoS*(Q320P) (fixed in C). Given that these variants all come with the exact same codon substitutions, we suspect that they were the result of a very early cross-contamination event, when the evolution machine was still being prototyped. It is not clear whether these variants grant any fitness advantage – we were not able to detect any effect on growth rate, growth dynamics, morphology, chromosome replication or sticking. In addition, we performed a replay of the first 2,500 generations of evolution and did not detect these variants (or any other *rpoS* variant) in the replay, confirming that they did not independently arise in all populations because of a high fitness advantage.

Evidence from missing coverage and new junctions was inspected separately. Overall, only a handful of structural mutations reached fixation in this experiment. No large duplication and only eleven large deletions reached fixation, three of which being an excision of the cryptic prophage CP4-6 (Extended Data Fig. 9A). There is at least one large inversion in F (Extended Data Fig. 9B). However, as the two *insH* genes between which recombination occurred are larger than the short-read sequencing length, this inversion could not be detected from short reads alone. Therefore, similar inversions in other populations cannot be ruled out.

Due to Breseq only processing one sample at a time, the same mutation was often registered in two different formats at different time points. A simple example of that would be the deletion of an A early in the experiment, followed by the later deletion of a T next to it. This would be registered as a single AT deletion, and the original A-deletion would appear to revert. There were many configurations of this type, that we corrected programmatically. We refer the reader to the comments in the source code for more details about the exact algorithms we used.

In addition, we observed a large number of changes in long repeats of the same nucleotide, especially in hypermutators. As some of these loci changed constantly during evolution, the associated genes may be given undue weight in downstream analyses. Therefore, we consolidated all the changes in repeats of the same nucleotide in the same population into a single mutation, simply keeping track of the length of the repeat over time, and counting only as one in statistical analyses.

The cross-contaminations were disentangled digitally in a parsimonious way. Where necessary, the frequencies of variants were adjusted according to the inferred frequency of the original and contaminating clades within the population. Three of the eight reactors were taken over by descendants of population F during the first half of the experiment, so the lineage occupying a reactor is not always the one that started in it. Throughout the datasets and in Extended Data Fig. 8C, we therefore name the three replaced lineages **X**, **Y** and **Z**: X occupied reactor E until 30,000 generations (and is the lineage that acquired the *mutL*(Δ6) allele), Y occupied reactor G until 32,500 generations, and Z occupied reactor H until 20,000 generations. The letters A to H always designate the lineage currently growing in the corresponding reactor.

We then attempted to remove all the sequencing artifacts while preserving as many real variants as possible. First, we excluded variants if either:

- They never reached a frequency of at least 10% in the entire experiment (in any lineage),
- They were never detected in at least 5 reads from the same sample, if that sample had a coverage above 30 for that locus,
- Variants that never exceeded 50%, if they appeared as isolated detections five times or more, or if the presence of the variant was not positively autocorrelated between consecutive timepoints — a real variant is expected to persist across successive samples, whereas a recurrent sequencing error appears sporadically.

Furthermore, we noticed that variants would often remain at an intermediate frequency for an extended period of time, while other (real) variants swept from zero to 100% in the meantime. If the variant was really present beforehand, then its frequency should also have gone to 100% during the genetic sweep. This criterion was used to prune additional artifacts.

On some occasions, a secondary mutation later in the experiment masked a variant that previously existed within the deletion. When this was identified, the frequency of the masked variant was set to 1, to make it clear that the first variant did not actually revert to the wild-type sequence. An example of that is position 3213852 in population D, which first mutates from T to G, then gets over-written by a mutation to A later in the experiment.

We then attributed each mutation to the mutator background under which it appeared, by comparing the trace of allele frequencies with that of the hypermutator alleles. In case of ambiguity, we assumed that the mutation occurred in the clade with the highest mutation rate.

For all analyses that depend on which gene is potentially affected by a given mutation, we considered that an intragenic mutation only affects the gene in which it occurred. For intergenic mutations, we considered that the genes immediately downstream of the intergenic regions (according to gene orientation) were affected, as well as any other genes in the same transcriptional unit, based on the RegulonDB dataset [10].

To estimate the enrichment of mutations of a specific kind, or in a specific region of the chromosome, we compare it to a neutral model:

- When comparing different regions of the chromosome (e.g., intergenic regions, promoters…), we use the total size of these regions (in bp), divided by the total size of the chromosome.
- When comparing amino-acid substitutions (e.g., for synonymous vs. non-synonymous mutations), we account for:

**–** The number of opportunities available on the entire chromosome for each substitution (which depends on how many original amino-acids of each kind there are, as well as the number of substitutions that can be realized with one SNP).
**–** The mutation spectrum of the strain in which each mutation appeared. Since different mutator alleles change what kind of substitutions are likely to occur, the frequency of the different amino-acid substitutions is different, even in the absence of selection. We estimate these frequencies based on SNPs that occurred in intergenic region in the same mutator background. For each intergenic mutation, we consider the two orientations and the three possible reading frames, and look at which substitutions this would correspond to if the intergenic region had been a coding sequence.

For analyses related to evolutionary convergence, we discarded all mutations that changed the number of nucleotides in a long (5 or more) repeat of the same nucleotide. On some occasions, the exact same mutation occurred several times in two separate populations derived from the same parent, following a cross-contamination. In that case, it is possible that this mutation occurred only once before the cross-contamination, but only reached a detectable level later in experiment, after contamination. However, for each of the 5 times this happened, we were able to confirm the mutations were independent by finding pre-existing mutations that fixed before the appearance of the convergent mutations, indicating that these mutations occurred in distinct backgrounds.

## Supplementary Note 4 - Additional discussion on the origin of hypermutators

Hypermutators in ALE are generally thought to emerge through second-order selection, as they hitchhike with subsequent beneficial mutations [11, 12]. Using the allele frequencies over time from our sequencing data, we can identify the variants that fixed at the same time as each mutator, narrowing down the list of mutations it could have hitchhiked with. In some cases, this leaves few candidates: 8 for D, and 5 for F, excluding synonymous mutations.

Strikingly, in all cases, this includes the *fhuA* mutations that granted resistance to the lytic Φ80 phage (Extended Data Fig. 8C). The other hitchhikees can be plausibly linked to faster growth (*metZ*, *rpoD*, *flhD*), and others to adhesion (*fimE*, *ecpD*). In other words, the potential hitchhikees span the entire range of traits selected for during this experiment.

In fact, it is conspicuous that hypermutators emerged specifically during a period of the experiment where cells could gain fitness in three distinct ways:

- Adhesion to the reactors was favorable due to the 4h-transfer period,
- The lytic phage was propagating, selecting for resistance,
- Habitual turbidostat dilutions selected for faster growth.

Supposing these dimensions are mostly orthogonal, in the sense that no pleiotropic mutation can improve all three at the same time, this could have encouraged the emergence of hypermutators, by tilting the distribution of fitness effects in a more favorable direction. This is also consistent with the mutator later reverting, when faster growth became the only trait under selection – this is especially likely if beneficial mutations are common in the case of sticking or phage resistance, but much rarer in the case of fast growth. It also explains the fact that, in populations B and C, where the prophage conversion event occurred after the period when the machine was selecting for biofilms, no hypermutator was selected.

Of note, the fact that the mutator in D could only have hitchhiked with 8 other mutations means that any explanation based on hitchhiking is likely incomplete. The pMutS allele increases mutation rate only by about 5-fold. Given the population size in this experiment is about 500 million, and the mutator initially starts with one individual, a single beneficial mutation is still 100 million times more likely to occur in any of the non-mutator cells. Even finding all the pMutS allele’s eight “hitchhikees” at the same time is more than a thousand times more likely to occur in the majority of nonmutator cells [13]. The exact conditions that make the selection of hypermutators possible or not depend on factors not directly measurable here [14], but this experiment is apparently close to the limits where the hitchhiking scenario is possible, and other scenarios deserve to be explored in future studies.

## Supplementary Note 5 - Oligonucleotides used in this study

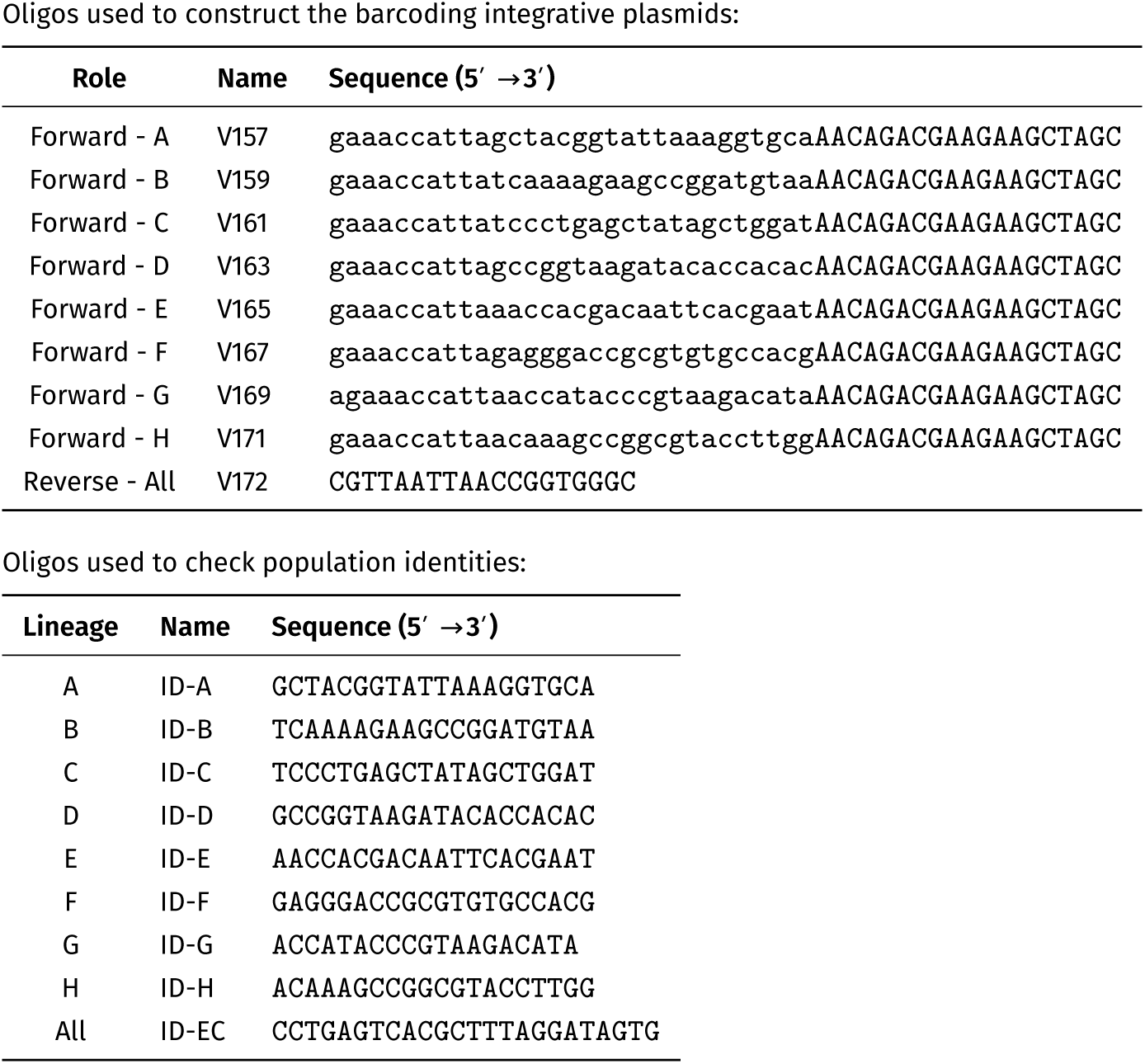

## References

(1) Lenski, R. E. Revisiting the Design of the Long-Term Evolution Experiment with Escherichia coli. Journal of Molecular Evolution 2023, 91, 241–253.

(2) Lenski, R. E. Experimental evolution and the dynamics of adaptation and genome evolution in microbial populations. The ISME Journal 2017, 11, Publisher: Nature Publishing Group, 2181–2194.

(3) Sezonov, G.; Joseleau-Petit, D.; D’Ari, R. Escherichia coli Physiology in Luria-Bertani Broth. Journal of Bacteriology 2007, 189, 8746–8749.

(4) Sandberg, T. E.; Salazar, M. J.; Weng, L. L.; Palsson, B. O.; Feist, A. M. The emergence of adaptive laboratory evolution as an efficient tool for biological discovery and industrial biotechnology. Metabolic Engineering 2019, 56, 1–16.

(5) De Crécy-Lagard, V. A.; Bellalou, J.; Mutzel, R.; Marlière, P. Long term adaptation of a microbial population to a permanent metabolic constraint: overcoming thymineless death by experimental evolution of Escherichia coli. BMC Biotechnology 2001, 1, 10.

(6) Gibson, B.; Wilson, D. J.; Feil, E.; Eyre-Walker, A. The distribution of bacterial doubling times in the wild. Proceedings of the Royal Society B: Biological Sciences 2018, 285, 20180789.

(7) Ghigo, J.-M. Natural conjugative plasmids induce bacterial biofilm development. Nature 2001, 412, 442–445.

(8) Reisner, A.; Haagensen, J. A. J.; Schembri, M. A.; Zechner, E. L.; Molin, S. Development and maturation of Escherichia coli K-12 biofilms. Molecular Microbiology 2003, 48, _eprint: https://onlinelibrary.wiley.com/doi/pdf/10.1046/j.1365-2958.2003.03490.x, 933–946.

(9) Gally, D. L.; Leathart, J.; Blomfield, I. C. Interaction of FimB and FimE with the fim switch that controls the phase variation of type 1 fimbriae in Escherichia coli K-12. Molecular Microbiology 1996, 21, _eprint: https://onlinelibrary.wiley.com/doi/abs/10.1046/j.1365-2958.1996.311388.x, 725–738.

(10) Sauer, M. M.; Jakob, R. P.; Eras, J.; Baday, S.; Eriş, D.; Navarra, G.; Bernèche, S.; Ernst, B.; Maier, T.; Glockshuber, R. Catch-bond mechanism of the bacterial adhesin FimH. Nature Communications 2016, 7, 10738.

(11) Yoshida, M.; Thiriet-Rupert, S.; Mayer, L.; Beloin, C.; Ghigo, J.-M. Selection for nonspecific adhesion is a driver of FimH evolution increasing Escherichia coli biofilm capacity. microLife 2022, 3, uqac001.

(12) Good, B. H.; McDonald, M. J.; Barrick, J. E.; Lenski, R. E.; Desai, M. M. The dynamics of molecular evolution over 60,000 generations. Nature 2017, 551, 45–50.

(13) Sniegowski, P. D.; Gerrish, P. J.; Lenski, R. E. Evolution of high mutation rates in experimental populations of E. coli. Nature 1997, 387, 703–705.

(14) Shaver, A. C.; Dombrowski, P. G.; Sweeney, J. Y.; Treis, T.; Zappala, R. M.; Sniegowski, P. D. Fitness Evolution and the Rise of Mutator Alleles in Experimental Escherichia coli Populations. Genetics 2002, 162, 557–566.

(15) Wielgoss, S.; Barrick, J. E.; Tenaillon, O.; Wiser, M. J.; Dittmar, W. J.; Cruveiller, S.; Chane-Woon-Ming, B.; Médigue, C.; Lenski, R. E.; Schneider, D. Mutation rate dynamics in a bacterial population reflect tension between adaptation and genetic load. Proceedings of the National Academy of Sciences of the United States of America 2013, 110, 222–227.

(16) LaCroix, R. A.; Sandberg, T. E.; O’Brien, E. J.; Utrilla, J.; Ebrahim, A.; Guzman, G. I.; Szubin, R.; Palsson, B. O.; Feist, A. M. Use of adaptive laboratory evolution to discover key mutations enabling rapid growth of Escherichia coli K-12 MG1655 on glucose minimal medium. Applied and Environmental Microbiology 2015, 81, 17–30.

(17) Tenaillon, O.; Barrick, J. E.; Ribeck, N.; Deatherage, D. E.; Blanchard, J. L.; Dasgupta, A.; Wu, G. C.; Wielgoss, S.; Cruveiller, S.; Médigue, C.; Schneider, D.; Lenski, R. E. Tempo and mode of genome evolution in a 50,000-generation experiment. Nature 2016, 536, 165–170.

(18) Catoiu, E. A.; Phaneuf, P.; Monk, J.; Palsson, B. O. Whole-genome sequences from wild-type and laboratory-evolved strains define the alleleome and establish its hallmarks. Proceedings of the National Academy of Sciences 2023, 120, e2218835120.

(19) Schaub, R. E.; Hayes, C. S. Deletion of the RluD pseudouridine synthase promotes SsrA peptide tagging of ribosomal protein S7. Molecular microbiology 2011, 79, 331–341.

(20) Uno, M.; Ito, K.; Nakamura, Y. Functional specificity of amino acid at position 246 in the tRNA mimicry domain of bacterial release factor 2. Biochimie 1996, 78, 935–943.

(21) Browning, D. F.; Hobman, J. L.; Busby, S. J. W. Laboratory strains of Escherichia coli K-12: things are seldom what they seem. Microbial Genomics 2023, 9, mgen000922.

(22) Hansen, A.-M.; Qiu, Y.; Yeh, N.; Blattner, F. R.; Durfee, T.; Jin, D. J. SspA is required for acid resistance in stationary phase by downregulation of H-NS in Escherichia coli. Molecular Microbiology 2005, 56, 719–734.

(23) Wang, F.; Shi, J.; He, D.; Tong, B.; Zhang, C.; Wen, A.; Zhang, Y.; Feng, Y.; Lin, W. Structural basis for transcription inhibition by *E. coli* SspA. Nucleic Acids Research 2020, 48, 9931–9942.

(24) Lou, J.; Cai, J.; Hu, X.; Liang, Y.; Sun, Y.; Zhu, Y.; Meng, Q.; Zhu, T.; Gao, H.; Yu, Z.; Yin, J. The stringent starvation protein SspA modulates peptidoglycan synthesis by regulating the expression of peptidoglycan synthases. Molecular Microbiology 2022, 118, _eprint: https://onlinelibrary.wiley.com/doi/pdf/10.1111/mmi.14996, 716–730.

(25) Hansen, A.-M.; Lehnherr, H.; Wang, X.; Mobley, V.; Jin, D. J. Escherichia coli SspA is a transcription activator for bacteriophage P1 late genes. Molecular Microbiology 2003, 48, 1621–1631.

(26) Lopez, S. C.; Lee, Y.; Zhang, K.; Shipman, S. L. SspA is a transcriptional regulator of CRISPR adaptation in E. coli. Nucleic Acids Research 2025, 53, gkae1244.

(27) Schavemaker, P. E.; Lynch, M. Flagellar energy costs across the tree of life. eLife 2022, 11, ed. by Michelot, A.; Walczak, A. M.; Loiseau, E., e77266.

(28) Ramírez Santos, J.; Contreras Ferrat, G.; Gómez Eichelmann, M. C. [Stationary phase in Escherichia coli]. Revista Latinoamericana De Microbiologia 2005, 47, 92–101.

(29) Blount, Z. D. The unexhausted potential of E. coli. eLife 2015, 4, Publisher: eLife Sciences Publications, Ltd, e05826.

(30) Pletnev, P.; Osterman, I.; Sergiev, P.; Bogdanov, A.; Dontsova, O. Survival guide: Escherichia coli in the stationary phase. Acta Naturae 2015, 7, 22–33.

(31) Karve, S.; Wagner, A. Environmental complexity is more important than mutation in driving the evolution of latent novel traits in E. coli. Nature Communications 2022, 13, 5904.

(32) Dantas, G.; Sommer, M. O. A.; Oluwasegun, R. D.; Church, G. M. Bacteria Subsisting on Antibiotics. Science 2008, 320, 100–103.

(33) Grant, N. A.; Abdel Magid, A.; Franklin, J.; Dufour, Y.; Lenski, R. E. Changes in Cell Size and Shape during 50,000 Generations of Experimental Evolution with Escherichia coli. Journal of Bacteriology 2021, 203, 10.1128/jb.00469-20.

(34) Jaishankar, J.; Srivastava, P. Molecular Basis of Stationary Phase Survival and Applications. Frontiers in Microbiology 2017, 8, 2000.

(35) Lange, R.; Hengge-Aronis, R. Growth phase-regulated expression of bolA and morphology of stationary-phase Escherichia coli cells are controlled by the novel sigma factor sigma S. Journal of Bacteriology 1991, 173, 4474– 4481.

(36) Typas, A.; Banzhaf, M.; Gross, C. A.; Vollmer, W. From the regulation of peptidoglycan synthesis to bacterial growth and morphology. Nature reviews. Microbiology 2011, 10, 123–136.

(37) Karve, S.; Wagner, A. Multiple Novel Traits without Immediate Benefits Originate in Bacteria Evolving on Single Antibiotics. Molecular Biology and Evolution 2022, 39, msab341.

(38) Bonhivers, M.; Ghazi, A.; Boulanger, P.; Letellier, L. FhuA, a transporter of the Escherichia coli outer membrane, is converted into a channel upon binding of bacteriophage T5. The EMBO journal 1996, 15, 1850–1856.

(39) Rotman, E.; Kouzminova, E.; Plunkett, G.; Kuzminov, A. Genome of Enterobacteriophage Lula/phi80 and insights into its ability to spread in the laboratory environment. Journal of Bacteriology 2012, 194, 6802–6817.

(40) Rotman, E.; Amado, L.; Kuzminov, A. Unauthorized Horizontal Spread in the Laboratory Environment: The Tactics of Lula, a Temperate Lambdoid Bacteriophage of Escherichia coli. PLoS ONE 2010, 5, e11106.

(41) Harms, A.; Fino, C.; Sørensen, M. A.; Semsey, S.; Gerdes, K. Prophages and Growth Dynamics Confound Experimental Results with Antibiotic-Tolerant Persister Cells. mBio 2017, 8, 10.1128/mbio.01964-17.

(42) Herrick, J.; Sclavi, B. Ribonucleotide reductase and the regulation of DNA replication: an old story and an ancient heritage. Molecular Microbiology 2007, 63, _eprint: https://onlinelibrary.wiley.com/doi/pdf/10.1111/j.1365-2958.2006.05493.x, 22–34.

(43) Odsbu, I.; Morigen; Skarstad, K. A Reduction in Ribonucleotide Reductase Activity Slows Down the Chromosome Replication Fork but Does Not Change Its Localization. PLOS ONE 2009, 4, e7617.

(44) Maki, H.; Kornberg, A. The polymerase subunit of DNA polymerase III of Escherichia coli. II. Purification of the alpha subunit, devoid of nuclease activities. The Journal of Biological Chemistry 1985, 260, 12987–12992.

(45) Cooper, S.; Helmstetter, C. E. Chromosome replication and the division cycle of Escherichia coli Br. Journal of Molecular Biology 1968, 31, 519–540.

(46) Skarstad, K.; Boye, E.; Steen, H. B. Timing of initiation of chromosome replication in individual Escherichia coli cells. The EMBO Journal 1986, 5, 1711–1717.

(47) Huang, D.; Johnson, A. E.; Sim, B. S.; Lo, T. W.; Merrikh, H.; Wiggins, P. A. The in vivo measurement of replication fork velocity and pausing by lag-time analysis. Nature Communications 2023, 14, 1762.

(48) Ellwood, M.; Nomura, M. Chromosomal locations of the genes for rRNA in Escherichia coli K-12. Journal of Bacteriology 1982, 149, 458–468.

(49) Couturier, E.; Rocha, E. P. C. Replication-associated gene dosage effects shape the genomes of fast-growing bacteria but only for transcription and translation genes. Molecular Microbiology 2006, 59, 1506–1518.

(50) Bremer, H.; Dennis, P. P. Modulation of Chemical Composition and Other Parameters of the Cell at Different Exponential Growth Rates. EcoSal Plus 2008, 3, 10.1128/ecosal.5.2.3.

(51) Bhat, D.; Hauf, S.; Plessy, C.; Yokobayashi, Y.; Pigolotti, S. Speed variations of bacterial replisomes. eLife 2022, 11, ed. by Nourmohammad, A.; Tyler, J. K.; Amir, A., e75884.

(52) Makiela-Dzbenska, K.; Maslowska, K. H.; Kuban, W.; Gawel, D.; Jonczyk, P.; Schaaper, R. M.; Fijalkowska, I. J. Replication fidelity in E. coli: differential leading and lagging strand effects for dnaE antimutator alleles. DNA repair 2019, 83, 102643.

(53) Li, Q.-S.; Shu, Y.-G.; Fu, W.-B.; Ou-Yang, Z.-C.; Li, M. The possible fidelity-speed-proofreading cost trade-offs in DNA replication due to the exonuclease proofreading, Pages: 2021.02.18.431768 Section: New Results, 2021.

(54) Lee, M.-C.; Marx, C. J. Repeated, Selection-Driven Genome Reduction of Accessory Genes in Experimental Populations. PLoS Genetics 2012, 8, e1002651.

(55) Vernyik, V.; Karcagi, I.; Tímár, E.; Nagy, I.; Györkei, Á.; Papp, B.; Györfy, Z.; Pósfai, G. Exploring the fitness benefits of genome reduction in Escherichia coli by a selection-driven approach. Scientific Reports 2020, 10, 7345.

(56) Lynch, M.; Conery, J. S. The origins of genome complexity. Science (New York, N.Y.) 2003, 302, 1401–1404.

(57) Lynch, M.; Marinov, G. K. The bioenergetic costs of a gene. Proceedings of the National Academy of Sciences 2015, 112, 15690–15695.

(58) Price, M. N.; Arkin, A. P. Weakly Deleterious Mutations and Low Rates of Recombination Limit the Impact of Natural Selection on Bacterial Genomes. mBio 2015, 6, 10.1128/mbio.01302-15.

(59) Akashi, H.; Gojobori, T. Metabolic efficiency and amino acid composition in the proteomes of Escherichia coli and Bacillus subtilis. Proceedings of the National Academy of Sciences 2002, 99, 3695–3700.

(60) Zhang, H.; Hellweger, F. L.; Luo, H. Genome reduction occurred in early Prochlorococcus with an unusually low effective population size. The ISME journal 2024, 18, wrad035.

(61) Mira, A.; Ochman, H.; Moran, N. A. Deletional bias and the evolution of bacterial genomes. Trends in genetics: TIG 2001, 17, 589–596.

(62) Sela, I.; Wolf, Y. I.; Koonin, E. V. Theory of prokaryotic genome evolution. Proceedings of the National Academy of Sciences of the United States of America 2016, 113, 11399–11407.

(63) Gaal, T.; Bartlett, M. S.; Ross, W.; Turnbough, C. L.; Gourse, R. L. Transcription Regulation by Initiating NTP Concentration: rRNA Synthesis in Bacteria. Science 1997, 278, 2092–2097.

(64) St-Pierre, F.; Cui, L.; Priest, D. G.; Endy, D.; Dodd, I. B.; Shearwin, K. E. One-Step Cloning and Chromosomal Integration of DNA. ACS Synthetic Biology 2013, 2, 537–541.

(65) Cutler, K. J.; Stringer, C.; Lo, T. W.; Rappez, L.; Stroustrup, N.; Brook Peterson, S.; Wiggins, P. A.; Mougous, J. D. Omnipose: a high-precision morphology-independent solution for bacterial cell segmentation. Nature Methods 2022, 19, 1438–1448.

(66) Deatherage, D. E.; Barrick, J. E. Identification of mutations in laboratory-evolved microbes from next-generation sequencing data using breseq. Methods in Molecular Biology (Clifton, N.J.) 2014, 1151, 165–188.

(67) Salgado, H.; Gama-Castro, S.; Lara, P.; Mejia-Almonte, C.; Alarcón-Carranza, G.; López-Almazo, A. G.; Betancourt-Figueroa, F.; Peña-Loredo, P.; Alquicira-Hernández, S.; Ledezma-Tejeida, D.; Arizmendi-Zagal, L.; Mendez-Hernandez, F.; Diaz-Gomez, A. K.; Ochoa-Praxedis, E.; Muñiz-Rascado, L. J.; García-Sotelo, J. S.; Flores-Gallegos, F. A.; Gómez, L.; Bonavides-Martínez, C.; del Moral-Chávez, V. M.; Hernández-Alvarez, A. J.; Santos-Zavaleta, A.; Capella-Gutierrez, S.; Gelpi, J. L.; Collado-Vides, J. RegulonDB v12.0: a comprehensive resource of transcriptional regulation in E. coli K-12. Nucleic Acids Research 2023, 52, D255–D264.

(68) Goodall, E. C. A.; Robinson, A.; Johnston, I. G.; Jabbari, S.; Turner, K. A.; Cunningham, A. F.; Lund, P. A.; Cole, J. A.; Henderson, I. R. The Essential Genome of Escherichia coli K-12. mBio 2018, 9, e02096–17.

(69) Quinones-Olvera, N.; Owen, S. V.; McCully, L. M.; Marin, M. G.; Rand, E. A.; Fan, A. C.; Martins Dosumu, O. J.; Paul, K.; Sanchez Castaño, C. E.; Petherbridge, R.; Paull, J. S.; Baym, M. Diverse and abundant phages exploit conjugative plasmids. Nature Communications 2024, 15, 3197.

## Supplementary References

(1) Toprak, E.; Veres, A.; Yildiz, S.; Pedraza, J. M.; Chait, R.; Paulsson, J.; Kishony, R. Building a morbidostat: an automated continuous-culture device for studying bacterial drug resistance under dynamically sustained drug inhibition. Nature Protocols 2013, 8, 555–567.

(2) Agladze, K.; Wang, X.; Romeo, T. Spatial periodicity of Escherichia coli K-12 biofilm microstructure initiates during a reversible, polar attachment phase of development and requires the polysaccharide adhesin PGA. Journal of Bacteriology 2005, 187, 8237–8246.

(3) Wang, L.; Keatch, R.; Zhao, Q.; Wright, J. A.; Bryant, C. E.; Redmann, A. L.; Terentjev, E. M. Influence of type I fimbriae and fluid shear stress on bacterial behavior and multicellular architecture of early Escherichia coli biofilms at single-cell resolution. Applied and Environmental Microbiology 2018, 84, e02343–17.

(4) Williams, I.; Paul, F.; Lloyd, D.; Jepras, R.; Critchley, I.; Newman, M.; Warrack, J.; Giokarini, T.; Hayes, A. J.; Randerson, P. F.; Venables, W. A. Flow cytometry and other techniques show that Staphylococcus aureus undergoes significant physiological changes in the early stages of surface-attached culture. Microbiology 1999, 145, 1325– 1333.

(5) Wang, L.; Fan, D.; Chen, W.; Terentjev, E. M. Bacterial growth, detachment and cell size control on polyethylene terephthalate surfaces. Scientific Reports 2015, 5, 15159.

(6) Hubert, A.; Tabuteau, H.; Farasin, J.; Loncar, A.; Dufresne, A.; Méheust, Y.; Le Borgne, T. Fluid flow drives phenotypic heterogeneity in bacterial growth and adhesion on surfaces. Nature Communications 2024, 15, 6161.

(7) Antypas, H.; Zhang, T.; Choong, F. X.; Melican, K.; Richter-Dahlfors, A. Dynamic single cell analysis in a proximal-tubule-on-chip reveals heterogeneous epithelial colonization strategies of uropathogenic Escherichia coli under shear stress. FEMS Microbes 2023, 4, xtad007.

(8) Deatherage, D. E.; Barrick, J. E. Identification of mutations in laboratory-evolved microbes from next-generation sequencing data using breseq. Methods in Molecular Biology (Clifton, N.J.) 2014, 1151, 165–188.

(9) Rotman, E.; Kouzminova, E.; Plunkett, G.; Kuzminov, A. Genome of Enterobacteriophage Lula/phi80 and insights into its ability to spread in the laboratory environment. Journal of Bacteriology 2012, 194, 6802–6817.

(10) Salgado, H.; Gama-Castro, S.; Lara, P.; Mejia-Almonte, C.; Alarcón-Carranza, G.; López-Almazo, A. G.; Betancourt-Figueroa, F.; Peña-Loredo, P.; Alquicira-Hernández, S.; Ledezma-Tejeida, D.; Arizmendi-Zagal, L.; Mendez-Hernandez, F.; Diaz-Gomez, A. K.; Ochoa-Praxedis, E.; Muñiz-Rascado, L. J.; García-Sotelo, J. S.; Flores-Gallegos, F. A.; Gómez, L.; Bonavides-Martínez, C.; del Moral-Chávez, V. M.; Hernández-Alvarez, A. J.; Santos-Zavaleta, A.; Capella-Gutierrez, S.; Gelpi, J. L.; Collado-Vides, J. RegulonDB v12.0: a comprehensive resource of transcriptional regulation in E. coli K-12. Nucleic Acids Research 2023, 52, D255–D264.

(11) Taddei, F.; Radman, M.; Maynard-Smith, J.; Toupance, B.; Gouyon, P. H.; Godelle, B. Role of mutator alleles in adaptive evolution. Nature 1997, 387, 700–702.

(12) Raynes, Y.; Sniegowski, P. D. Experimental evolution and the dynamics of genomic mutation rate modifiers. Heredity 2014, 113, 375–380.

(13) Chao, L.; Cox, E. C. COMPETITION BETWEEN HIGH AND LOW MUTATING STRAINS OF ESCHERICHIA COLI. Evolution 1983, 37, 125–134.

(14) Tenaillon, O.; Toupance, B.; Le Nagard, H.; Taddei, F.; Godelle, B. Mutators, Population Size, Adaptive Landscape and the Adaptation of Asexual Populations of Bacteria. Genetics 1999, 152, 485–493.

